# Spatial and Temporal Visualization of Nascent RNA Folding

**DOI:** 10.64898/2026.12.15.774313

**Authors:** Edgar M. Faison, Patrick S. Irving, Rhese D. Thompson, Jeffrey E. Ehrhardt, Kevin M. Weeks, Qi Zhang

**Author notes:** Correspondence (K.M.W.), (Q.Z.).

## Abstract

Nascent RNA folding is believed to proceed vectorially, shaped by non-uniform transcription kinetics and transient intra-RNA interactions. However, direct structural visualization of co-transcriptional folding remains challenging, limiting our understanding of how transcription dynamics regulate RNA structure and function. Here, we present a chemical strategy to capture nascent RNA conformations at single-nucleotide resolution while resolving polymerase elongation with millisecond-scale resolution. Applying this technique to riboswitches across varying elongation rates, we find conformational dynamics of nascent transcripts cooperate with polymerase elongation kinetics, triggering RNA-structure-dependent pauses and elongation-rate-dependent structural transitions that gate gene regulation. Strikingly, a low-affinity synthetic ligand outcompetes the native high-affinity metabolite by engaging transcripts early before the full-length native structure emerges, thereby activating rather than repressing gene expression. These results reveal transcription-coupled folding as a fundamental layer of regulation distinct from sequence and equilibrium structure, providing a mechanistic framework for understanding RNA function and opening new avenues for RNA intervention.

## INTRODUCTION

RNA adopts hierarchical structures essential for eliciting biological functions.^1,2^ A remarkable feature common to diverse RNAs is their ability to undergo multi-step conformational transitions in response to distinct cellular cues. Many of these transitions occur during transcription, a process known as ‘co-transcriptional folding’, which diversifies the end-point conformations of a single transcript, thereby shaping its biological outcomes.^3–11^ Often, the fate of a nascent transcript depends on the relative timing of RNA polymerase (RNAP) elongation and RNA conformational equilibration from the nascent state to the thermodynamic equilibrium state, creating a dynamic interplay between transcription kinetics and nascent RNA folding propensity (Figure 1A).^12–14^

**Figure 1.**
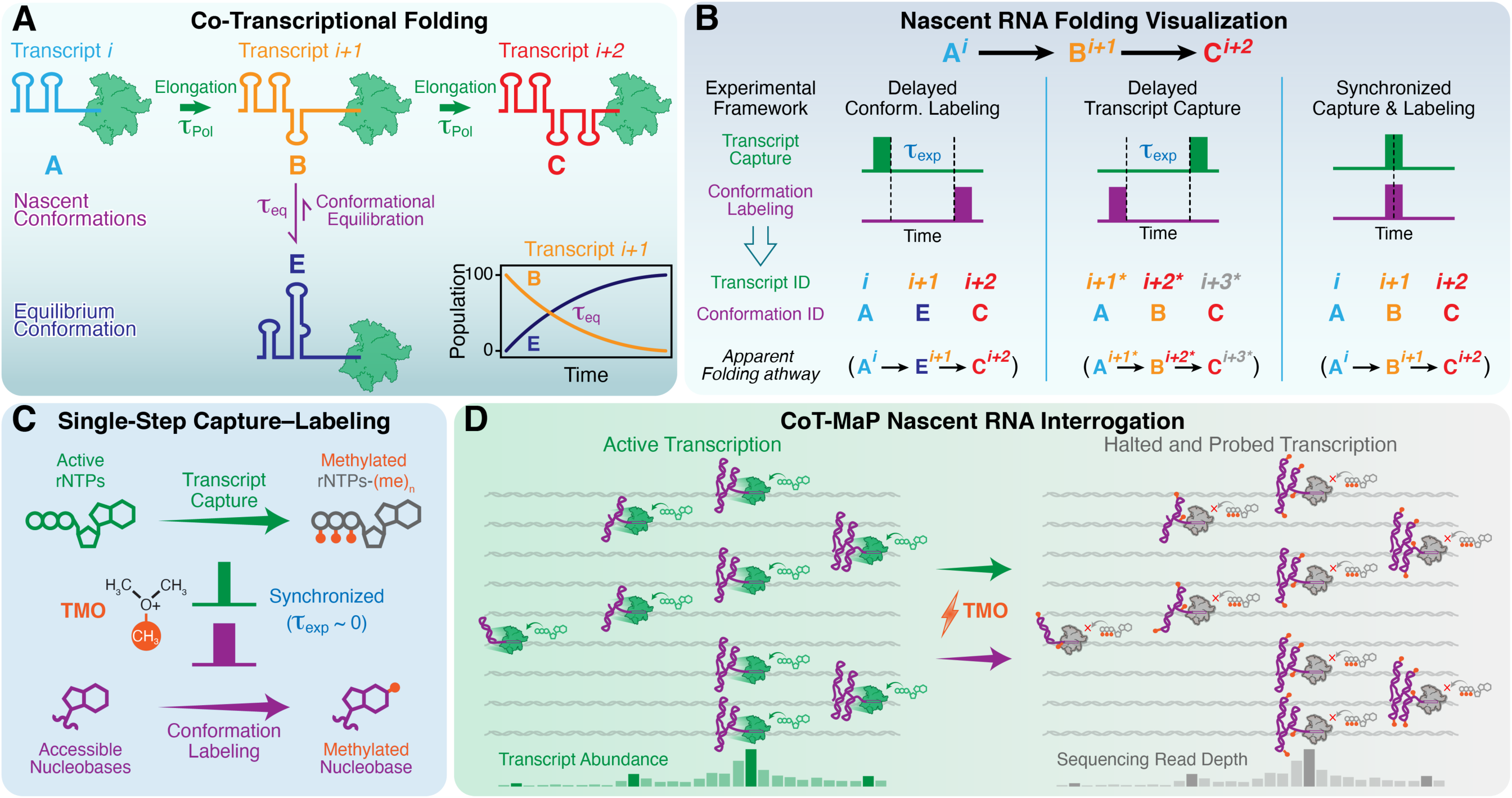
CoT-MaP profiles co-transcriptional folding of nascent transcripts. (A) During co-transcriptional folding, elongation of transcript *i* with nascent conformation A to transcript *i+1* places the nascent RNA at a branch point between two competing processes: conformational equilibration from nascent conformation B to equilibrium conformation E, and further elongation to transcript *i+2*, which adopts a distinct nascent conformation C. (B) Visualization of nascent RNA folding requires both transcript capture and conformation labeling. Delayed conformational labeling relative to transcript capture shifts the readout from the nascent state B*^i+^*^1^ toward the equilibrium state E*^i+^*^1^. Delayed transcript capture leads to conformational assignments of A, B, and C to longer transcripts, *i+1\**, *i+2\**, *i+3\**, where the asterisk denotes transcripts with length greater than or equal to the indicated value. Synchronized transcript capture and conformation labeling enable accurate visualization of nascent co-transcriptional folding. (C) TMO enables synchronized transcript capture and conformation labeling in a single step by methylating the phosphate groups of rNTPs while simultaneously modifying conformationally accessible nucleotides. (D) Schematic of CoT-MaP for probing co-transcriptional RNA folding. Upon addition of TMO, active transcription is halted while nascent RNA conformations are probed. The resulting sequencing read-depth profiles recapitulate transcript abundances shaped by transcription kinetics and time-dependent RNAP positions. Highlighted in the open box are 3’-terminal nucleotides that remain paired with the DNA template and evade chemical modification. See also Figure S1.

Defining co-transcriptional nascent RNA folding, therefore, requires the ability to simultaneously capture the transcript state and resolve its corresponding conformations (Figure 1B). Single-molecule techniques have enabled such measurements in real time, revealing how transcription kinetics modulate RNA folding.^15–24^ However, these methods lack the nucleotide-level resolution needed to define folding pathways and face technical challenges in cellular settings. In contrast, chemical probing approaches have provided single-nucleotide-resolution insights into co-transcriptional RNA folding both *in vitro* and in cells,^25–32^ revealing conformations of polymerase-engaged transcripts that differ from refolded counterparts. Yet many of these approaches rely on roadblocks or stalled complexes, creating an inherent experimental lag (τ_exp_) between transcript capture and conformation labeling. Delayed conformation labeling biases stalled transcripts toward non-natively equilibrated conformations, whereas delayed transcript capture maps nascent conformations onto longer transcripts, compromising the ability to resolve nascent folding pathways and to assess the influence of transcription kinetics (Figure 1B).

Here, we present Co-Transcriptional Mutational Profiling (CoT-MaP), a chemical probing strategy for direct visualization of nascent RNA folding during active transcription. In CoT-MaP, a single chemical reagent, *trimethyloxonium* (TMO), simultaneously arrests transcription and probes RNA conformation. By synchronizing millisecond-scale transcriptional arrest with single-nucleotide structural probing, CoT-MaP captures RNA secondary structure relative to transcript length effectively in real time, enabling folding trajectories to be resolved under native transcription conditions rather than after equilibration. Applying CoT-MaP to riboswitches, we directly visualized stepwise co-transcriptional folding trajectories of these ligand-dependent regulatory RNAs across varying elongation rates. We find that conformational dynamics of nascent transcripts cooperate with polymerase elongation kinetics, triggering RNA-structure-dependent pauses and elongation-rate-dependent structural transitions. These co-transcriptional events create discrete decision points that steer folding pathways and ultimately determine ligand-dependent gene regulation. Strikingly, we also find that a lower-affinity synthetic ligand outcompetes the native high-affinity metabolite by hijacking the folding pathway early during transcription before the full-length native structure is formed, thereby activating rather than repressing gene expression. This result demonstrates that the timing of co-transcriptional engagement, rather than equilibrium binding affinity alone, can dictate regulatory outcomes. Together, these findings establish that RNA structure is shaped not only by sequence and equilibrium folding, but also by the interplay between transcriptional kinetics and transient RNA conformational dynamics. By revealing transcription-coupled folding pathway selection as a fundamental layer of RNA regulation, our work provides a mechanistic framework for understanding RNA function and opens new opportunities to exploit co-transcriptional vulnerabilities for RNA-targeted intervention.

## RESULTS

### Co-transcriptional mutational profiling

CoT-MaP exploits single-step transcriptional halting and structural probing to simultaneously capture transcripts and resolve their nascent conformations (Figure 1C). A key advancement underlying CoT-MaP is the identification and application of TMO as a fast, nucleotide-resolution probe of RNA structure. We previously showed that TMO enables structure-dependent and time-resolved interrogation of RNA folding by rapidly methylating solvent-accessible nucleobases before self-quenching via hydrolysis within seconds.^33^ Here, we found that TMO also methylates the phosphoryl groups of ribonucleoside triphosphates (rNTPs) (Figures S1A–S1C). This reaction depletes free rNTPs at physiological concentrations, thereby blocking nucleotide incorporation and halting transcription elongation complexes (TECs). This TMO-driven transcription arrest recapitulates the near-instantaneous transcription quenching achieved with a chelator-denaturant mixture and is estimated to occur on the tens-of-milliseconds timescale, matching RNAP elongation rates (∼10–100 ms per nucleotide)^10^ to ensure accurate transcript capture (Figures S1D–S1F). Consistent with this mechanism, TMO-halted transcription can be reactivated by the addition of fresh rNTPs (Figure S1G).

The CoT-MaP strategy comprises nascent RNA interrogation, transcript-library preparation, sequencing, and structural analysis (Figures 1D and S1H). First, TMO is directly introduced into an active transcription reaction, where it halts transcription, reacts with RNA, and self-quenches. Single-step, time-resolved transcriptional halting and conformational probing by TMO enables the control of temporal parameters to interrogate distinct features of the co-transcriptional folding process. For example, bulk transcription rate can be modulated by adjusting rNTP concentration, and elongation time can be varied by controlling the timing of TMO addition. Next, TMO-treated transcripts are purified, ligated to 3’-end adaptors, subjected to MaP reverse transcription where sites of RNA modification are detected as sequence changes in the cDNA, and processed using standard next-generation sequencing (NGS) library protocols.^33,34^ In principle, this workflow should also be compatible with other sequencing platforms. To identify TEC-bound transcripts, sequencing reads are bioinformatically filtered to retain only those whose 3’-terminal nucleotides remain unmodified, consistent with base pairing to the template DNA within TECs.^35^ Reads are parsed into individual transcriptional intermediates to calculate TMO-induced nucleotide mutation rates. Because transcription is rapidly halted by rNTP depletion, sequencing read depth also recapitulates transcript abundances shaped by transcription kinetics (Figure 1D), including those enriched at intrinsic polymerase pause sites, as in similar methodologies.^36^ The resulting co-transcriptional reactivity matrix, which is generated by aligning reactivity profiles across transcript intermediates, provides single-nucleotide-resolution mapping of nascent RNA structures on the millisecond timescale of RNAP elongation (Figure S1H).

### Benchmarking with a compacted, kinetically robust riboswitch

We benchmarked CoT-MaP using the *B. cereus* fluoride riboswitch,^37^ a model system for ligand-dependent transcriptional regulation (Figure 2A).^25,29,30,38^ Fluoride binds to the riboswitch ligand-sensing aptamer domain and prevents terminator formation to activate transcription, even though the ligand-free (apo) and ligand-bound aptamers adopt identical pseudoknot structures.^38,39^ A key regulatory mechanism hinges on conformational dynamics: the apo aptamer transiently samples an excited state on the millisecond timescale, facilitating strand invasion and terminator formation, while fluoride binding suppresses this switching, thereby promoting transcription.^38^ These conformational dynamics have been proposed to enable robust ligand-dependent regulation across a wide range of transcription rates;^38^ however, the mechanism by which ligand sensing is integrated with transcription kinetics remains unresolved.

**Figure 2.**
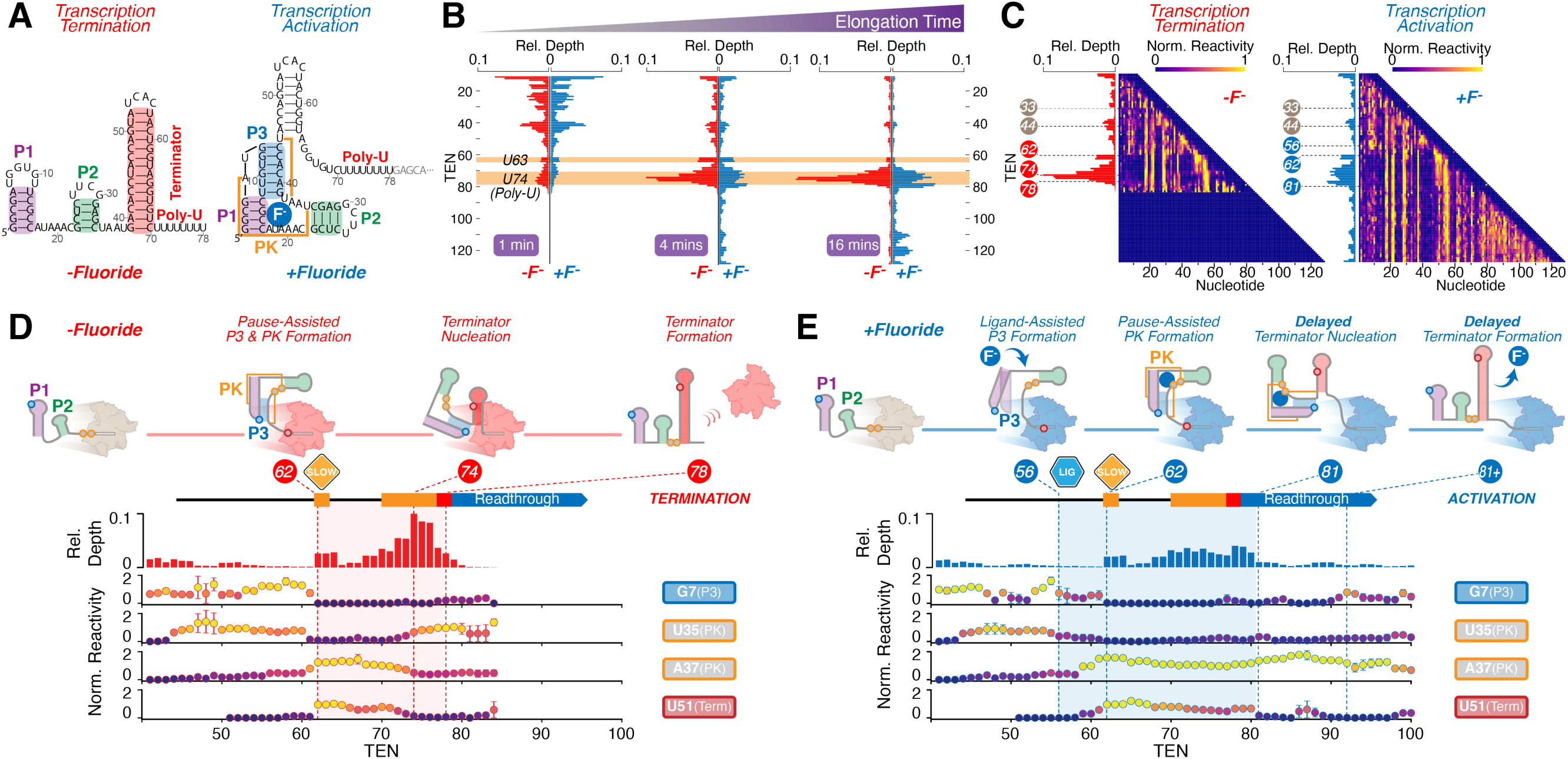
Co-transcriptional folding of the *B. cereus* crcB fluoride riboswitch. (A) Secondary structures of the fluoride riboswitch in its ligand-free, terminated, and ligand-bound, activated states. (B) Time-dependent read-depth profiles in the absence (red) and presence (blue) of 10 mM NaF under 3 μM rNTPs. (C) Reactivity matrices of CoT-MaP probed at 4 minutes in the absence (left) and presence (right) of 10 mM NaF under 3 μM rNTPs. (D-E) Representative residue-specific reactivity profiles and co-transcriptional folding pathways in the absence (D) and presence (E) of 10 mM NaF under 3 μM rNTPs, shown in the Transcript Ending Nucleotide (TEN) axis. “SLOW” and “LIG” signs indicate pertinent pause and ligand-induced folding sites. Plotted are average normalized reactivities from duplicates with standard deviations as error bars. See also Figures S2 – S5.

We first applied CoT-MaP in synchronized single-round transcription,^40^ initiating TECs under slow elongation (3 µM rNTPs) and probing the reaction with TMO at defined timepoints (Figures S2A and S2B). The resulting time-resolved read-depth profiles provided single-nucleotide resolution insights into transcriptional behavior (Figures 2B, S3A, and S3B). In the absence of fluoride, transcripts progressively accumulated at the poly-uridine (poly-U) stretch (U71–U78), peaking at the *<u>T</u>*ranscript *<u>E</u>*nding *<u>N</u>*ucleotide 74 (TEN74). Even after an extended elongation, few transcripts progressed beyond the termination site at U78. In contrast, the presence of 10 mM fluoride reduced accumulation at the poly-U region and promoted readthrough past U78, with longer transcripts being increasingly detected at later time points. Notably, these profiles also uncovered a previously uncharacterized transcriptional pause site (G62–A64), centered at U63 and consistently observed with and without fluoride. With a 14-nt footprint for *E. coli* RNAP,^35^ this pause location coincides with the emergence of the full aptamer from the polymerase, suggesting a potential role in ligand sensing before the competing terminator sequence is transcribed.

The corresponding reactivity matrices of CoT-MaP resolved extensive, stepwise structural transitions along the transcription coordinate (Figures 2C and S4A). Here, we observed progressive folding of key structural elements of the riboswitch, including P1, P2, the pseudoknot, and, in the absence of fluoride, the nucleation of the terminator stem. Under the slow transcription condition, these results generally align with prior roadblock-based structural probing,^25,29,30^ not only validating CoT-MaP as a method for co-transcriptional structural analysis but also establishing a baseline of near-equilibrium conformational states for interpreting transcription-rate-dependent folding pathways. Notably, CoT-MaP also unveiled that P2 formation and terminator nucleation both occur within the polymerase’s RNA exit channel, as reactivities at their 3’-ends are promptly quenched when the polymerase has transcribed only 10 nucleotides downstream, with concurrent read-depth enrichment at both sites further suggesting hairpin-stabilized RNAP pausing (Figures S4A).^12,41^ As described below, by enabling rational control of transcription kinetics, CoT-MaP further revealed previously unresolved features of ligand sensing by the fluoride riboswitch at single-nucleotide resolution, providing mechanistic insights into its robust gene regulation.^38^

In the apo state, the aptamer domain folds into the pseudoknot structure precisely at the pause site TEN62. This transition is hallmarked with decreases in reactivities at G7 and U35, which form Watson-Crick base pairs that shield their N1 and N3 from TMO modifications, respectively, as well as a sharp increase in reactivity at A37, which forms a reverse Hoogsteen pair and exposes its N1 for modification (Figures 2D and S4A). In contrast, ligand sensing begins as early as TEN56, at which fluoride binding promotes P3 folding, followed by complete pseudoknot formation at TEN62 (Figures 2E and S4A). Notably, the ligand-bound aptamer delays terminator nucleation needed during the poly-U decision-making window until the transcript completely exits the polymerase. Yet, time-dependent reactivity profiles indicate that readthrough transcripts eventually refold to the terminator structure, the thermodynamically most stable state, releasing the ligand (Figures S3A, S3B, and S4A).^30,38^ Hence, these observations suggest that the fluoride riboswitch primarily exploits kinetic rather than thermodynamic control to regulate gene expression.

How does the fluoride riboswitch achieve robust gene activation across transcription rates?^38^ Next, we repeated CoT-MaP under faster elongation (30 µM rNTPs, Figures S2C, S2D, S3C, and S3D). In the absence of fluoride, the co-transcriptional folding trajectory remains largely unchanged before the decision point; yet, fast elongation competes with terminator formation, increasing leaked ligand-free activation (Figures S4B and S5).^38^ Faster elongation also compresses the ligand-sensing window and delays formation of the ligand-bound aptamer until RNAP reaches the pause site centered at U63 (Figure S4B). To achieve robust ligand-dependent activation, this pause may serve as a critical checkpoint for ligand sensing, buffering ligand-dependent folding dynamics against changes in transcription rate. To test this hypothesis, kinetic simulations showed that shortening this pause increases the EC50 for fluoride-dependent transcription activation relative to the wild type over a range of transcription rates (Figure S5A). This prediction was further corroborated by transcription assays performed on the U63A/A46U mutant at different rNTP concentrations to modulate transcription rates (Figure S5B).

By capturing structural transitions at native transcriptional timescales, CoT-MaP uncovered kinetic checkpoints that have eluded prior approaches. Here, transcriptional pausing does not merely accompany folding; rather, pausing actively orchestrates the conformational trajectory of regulatory elements. These findings reveal a previously unrecognized layer of gene regulation in the fluoride riboswitch, in which these checkpoints embedded in transcription elongation govern its folding pathway and regulatory outcome.

### Transcription-rate-dependent folding of a multidomain RNA

Building on these insights in kinetic control, we turned to the *B. subtilis ribD* flavin mononucleotide (FMN) riboswitch (Figure 3A), a structurally complex, multidomain system that regulates transcription through hierarchical folding.^42^ Distinct features of the FMN riboswitch include its long-range tertiary interactions^43,44^ and a proposed integration of transcriptional pauses into its regulatory logic.^45^ The FMN riboswitch is also a general model for RNA-targeted therapeutics, with synthetic ligands exhibiting diverse and sometimes unexpected regulatory effects.^46–49^ Despite these seminal advances, the structural basis for the mechanistic coupling between transcription kinetics, folding pathways, and ligand recognition during co-transcriptional folding remains incompletely understood. As such, the FMN riboswitch offers a unique opportunity to dissect the co-transcriptional dynamics that underlie both natural regulation and therapeutic targeting of a multidomain RNA.

**Figure 3.**
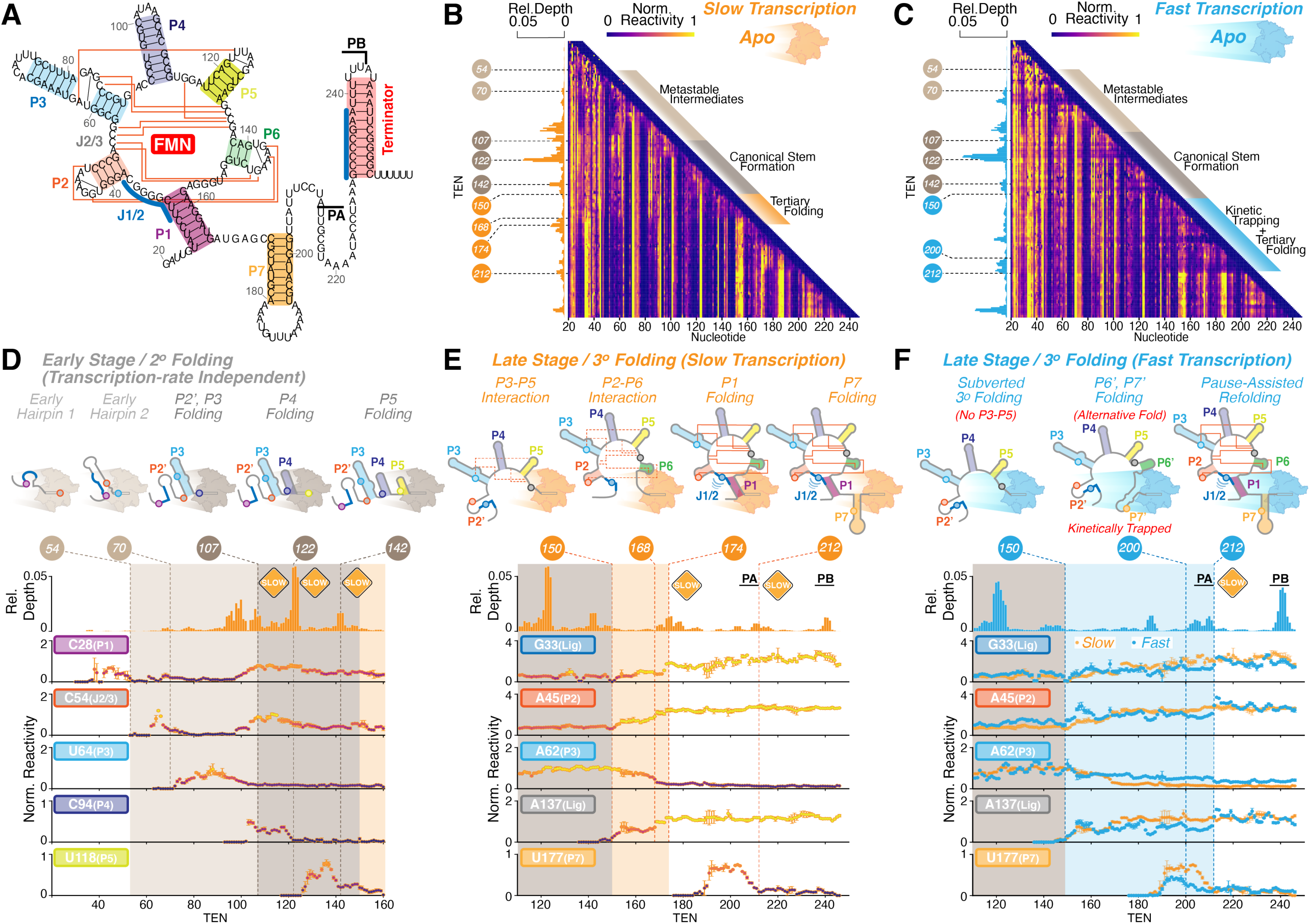
**Transcription-rate dependent folding of the apo *B. subtilis* ribD FMN riboswitch.**(A) Secondary structures of the FMN riboswitch in the FMN-bound and terminated state. (B and C) CoT-MaP read-depth and reactivity matrices of apo FMN riboswitch probed at 8 minutes under 3 μM rNTPs (B) and at 1 minute under 100 μM rNTPs (C) for slow and fast transcription conditions, respectively. (D) Representative residue-specific reactivity profiles and co-transcriptional folding pathway under slow transcription, featuring transcription-rate-independent folding of local secondary structures during the early stage of transcription. (E and F) Representative residue-specific reactivity profiles and co-transcriptional folding pathways under slow (E) and fast (F) transcription conditions, featuring transcription-rate-dependent folding of long-range tertiary structures during the late stage of transcription. “Slow” signs indicate pertinent pause sites. Plotted are average normalized reactivities from duplicates with standard deviations as error bars. See also Figures S6 – S8.

CoT-MaP analysis of the apo FMN riboswitch under slow and fast transcription revealed multi-phasic folding trajectories, comprising transcription-rate-independent and -dependent structural assemblies during the early and late stages of transcription, respectively (Figures 3B–3F, S6A, S6B, S7A, and S7B). During early transcription, rapid folding of local structures proceeds largely independently of transcription rate. In this stage, residues upstream of P3 undergo a series of transitions through metastable intermediates, including an initial short hairpin, an extended helix, and finally a P2’ helix that dynamically interconverts with the canonical P2 (Figures 3D and S8A). Meanwhile, downstream helices, P3, P4, and P5, fold sequentially within the RNAP RNA exit channel, and, as in the fluoride riboswitch, their co-occurrence with read-depth enrichment further suggests structure-dependent pausing (Figures 3D and S8A).^12,41^ These pauses could, in turn, act as structural checkpoints that reciprocally reinforce the reliable assembly of these local structures, rendering them insensitive to transcriptional rate, as evidenced by similar CoT-MaP profiles at 3 µM and 100 µM rNTPs (Figures S7A and S7B).

In contrast, the later stage of transcription, where long-range tertiary interactions emerge, exhibits strong dependence on transcription kinetics. Under slow transcription, tertiary contacts initially arise at TEN150, marked by reduced reactivities at P3 residues such as C62 that pair with partners in P5 (Figures 3E and S8B). These interactions are stabilized upon P6 formation by TEN168, which establishes long-range P2–P6 contacts and resolves the dynamic P2’/P2 equilibrium into the canonical P2 stem (Figures 3E and S8B). The resulting tertiary scaffold further constrains the global flexibility of the nascent transcript, as reflected by reduced reactivity in the 5’ half of P1, even though its 3’ half remains within the RNAP (Figures 3E and S8B). Full P1 formation becomes complete by TEN174, marking the final step of aptamer folding. This structural maturation is accompanied by increased accessibility of the J1/2 region, potentially priming it for anti-terminator formation (Figures 3E and S8B). Just six nucleotides downstream, CoT-MaP revealed a previously uncharacterized P7 stem, which folds promptly at the known RNAP Pause A site (TEN212) and persists through prolonged stalling at the subsequent Pause B site (TEN244) (Figures 3E and S8B).^45^

Under fast transcription, by contrast, the aptamer folding pathway is diverted into kinetically trapped intermediates that preclude proper long-range assembly (Figures 3F and S8C). At TEN174, not only are P3–P5 interactions impaired, but P1 folding also remains incomplete. Reactivity-guided secondary structure analysis suggested two non-native structures: a P6’ stem formed by extended pairing between J5/6 and J6/1, and a P7’ stem formed between the 3’-half of P1 and the 5’-half of P7 (Figures 3F and S8C). These alternative structures favor short-range contacts over native tertiary folds, effectively trapping the aptamer in a misfolded state. NMR analysis of a construct mimicking the P7’ intermediate supports the structural feasibility of this kinetic trap (Figures S7C and S7D). Remarkably, RNAP pausing at Pause A (TEN212) enables resolution of P7’ into the canonical P7, releasing the 3’-half of P1 and completing aptamer folding into its functional state (Figures 3F and S8C).

### Temporal control of ligand engagement through co-transcriptional folding

We examined how these distinct co-transcriptional pathways shape the timing and efficiency of FMN binding and, in turn, dictate regulatory outcomes. We assessed FMN-dependent folding under different transcription rates (Figures S6C and S6D). Remarkably, the ligand FMN has minimal effect on the folding of both local and long-range structures under slow transcription. The ligand-binding pocket also assembles independently, as indicated by nearly identical CoT-MaP profiles in the presence and absence of FMN (Figures 4A and S9A). Instead, FMN-dependent changes emerge abruptly at TEN174, coinciding with complete folding of the aptamer. At this stage, residues surrounding the binding site, such as A91, and those in the J1/2 region, such as G33, exhibit rapid decreases in reactivity. These transitions stabilize the J1/2 region, preventing it from anti-terminator formation and committing the transcript to FMN-mediated termination (Figures 4C and S10A).

**Figure 4.**
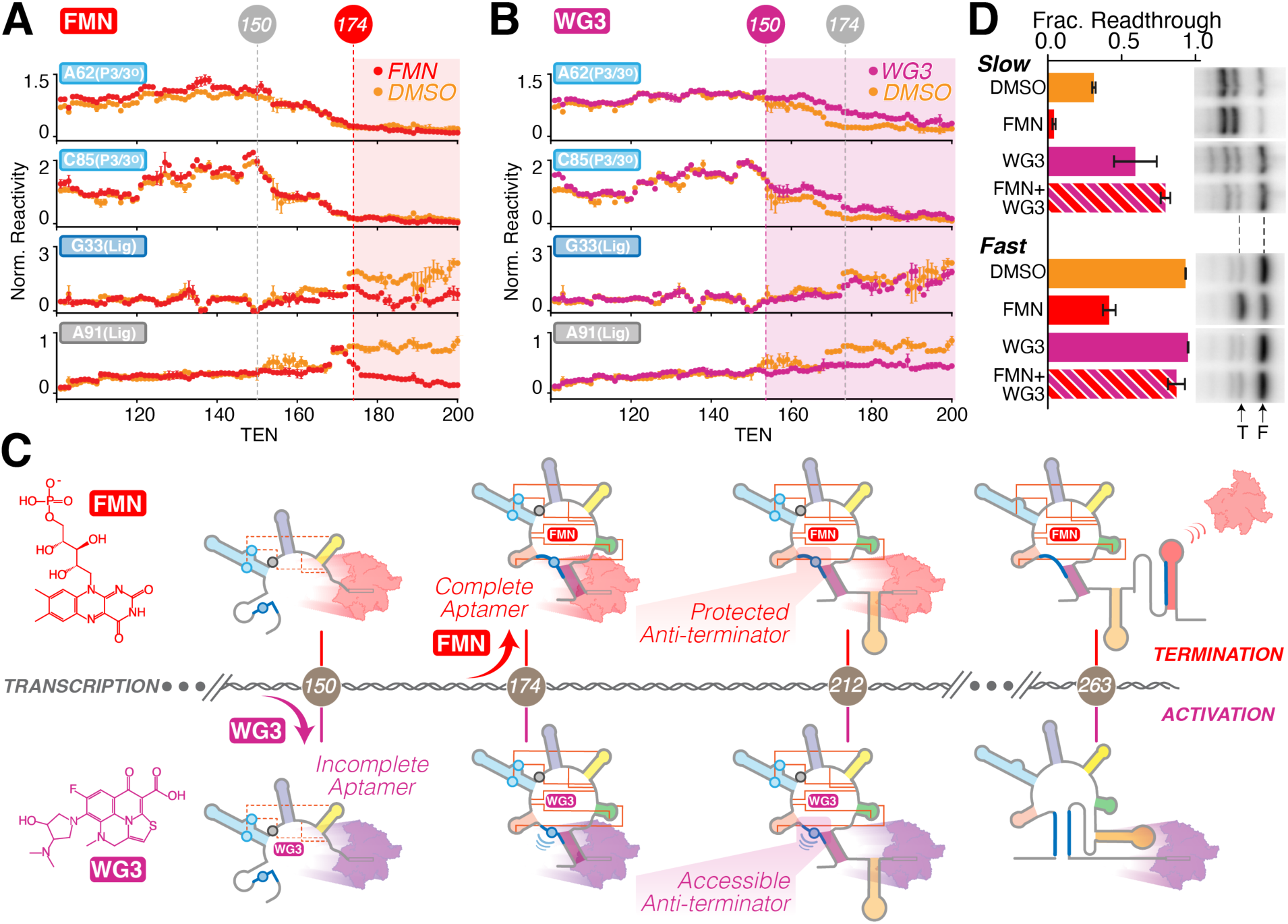
**Ligand-dependent regulations of the *B. subtilis* ribD FMN riboswitch.**(A-B) Representative reactivity profiles of residues in tertiary interactions and ligand binding pocket probed at 8 minutes under 3 μM rNTPs, featuring structural transitions in the presence of 500 μM FMN (A) and 500 μM WG3 (B). Plotted are average normalized reactivities from duplicates with standard deviations as error bars, overlayed onto ligand-free profiles in orange. (C) Co-transcriptional folding pathways and ligand-specific interactions in the presence of FMN and WG3. (D) Single-round transcriptional assays in the ligand-free (DMSO) and in the presence of 500 μM FMN, 500 μM WG3, and 500 μM FMN/WG3 with *E. coli* RNAP holoenzyme under 3 μM (slow) and 100 μM (fast) rNTPs. Shown are 10% PAGE denaturing gels separating the full-length (F) and terminated (T) transcripts. See also Figures S6, S9, and S10.

By contrast, under fast transcription, these post-TEN174 FMN-dependent changes are markedly attenuated (Figure S9B). Because the kinetically trapped P6’ and P7’ structures persist, they disrupt the ligand-binding pocket and impair FMN recognition, resulting in limited reactivity changes in residues in the pocket and J1/2 region. Notably, FMN-dependent reactivity changes at junction residues become prominent upon RNAP pausing at TEN212 (Pause A), suggesting that this transcriptional pause enables refolding of the kinetically trapped conformation and restores ligand responsiveness (Figure S9B). This observation not only aligns well with prior findings that eliminating these pause sites weakens FMN-dependent termination, but also unveils the structural basis for this biochemical effect.^45^ Together, these findings illustrate how transcription kinetics shape nascent RNA folding by biasing pathways toward either thermodynamically favored or kinetically trapped states, effects that can be further tuned by strategically positioned transcriptional pauses.

To this end, we analyzed the folding of the FMN riboswitch in the presence of WG3, a unique FMN analog developed to overcome resistance to riboswitch-targeted antibiotics, but unexpectedly did not elicit riboflavin-dependent antibacterial activity (Figures S6E and S6F).^47^ Remarkably, while WG3 does not affect local helices folding, we found that it engages with the nascent transcript much earlier than FMN (Figures 4B and S9C). As early as TEN150, key residues involved in P3–P5 tertiary interactions, such as A62 and C85, exhibit delayed or attenuated reactivity changes compared to apo and FMN-present conditions (Figure 4B). These disruptions extend to the ligand-binding pocket, such as A91, which no longer transitions into the high-reactivity intermediate state seen at TEN168 in other conditions. Instead, binding-site residues exhibit only minor increases in reactivity that persist beyond TEN174. Critically, in the presence of WG3, the J1/2 region, as represented by G33, remains highly reactive, resembling the apo conformation (Figures 4C and S10B). Notably, the early engagement of WG3 is largely unaffected by the elongation rate, which could be attributed to fast binding on-rates of this class of molecules relative to the timescale of transcription (Figure S9D).^47^

These ligand-dependent folding profiles reveal a regulatory pathway in which a properly folded aptamer is a prerequisite for FMN binding and transcription termination, with transcription kinetics and RNAP pausing acting in concert to shape regulatory outcomes (Figures S8 and S10). To corroborate these structural findings, we performed ligand-dependent single-round transcription assays under varying elongation conditions. As expected, FMN promotes efficient termination under slow transcription, resulting in only 4 ± 2% readthrough, but is significantly less effective under fast transcription, yielding 42 ± 5% readthrough (Figure 4D). By contrast, similar J1/2 behaviors were observed in WG3-bound and apo states, suggesting that, unlike FMN, WG3 does not induce termination. Indeed, WG3 not only fails to terminate, but instead enhances transcription relative to the apo riboswitch, with 59 ± 15% and 95 ± 1% readthrough under slow and fast transcription, respectively (Figure 4D). Given the slow off-rates of both ligands,^47^ we hypothesize that WG3, despite having ∼100-fold weaker affinity, may outcompete the native FMN by occupying the ligand-binding pocket earlier during transcription. Consistent with this model, under equimolar concentrations of FMN and WG3, WG3 overrides FMN-induced termination, yielding 80 ± 4% and 87 ± 6% readthrough under slow and fast transcription, respectively (Figure 4D). These results illustrate how vectorial co-transcriptional folding creates kinetically privileged binding windows that allow the weaker-binder WG3 to engage the aptamer before FMN, thereby redirecting the regulatory outcome.

## DISCUSSION

Co-transcriptional folding is a highly dynamic, non-equilibrium process shaped by the close temporal and spatial coupling between RNAP elongation and nascent RNA folding. Accordingly, a predictive understanding of co-transcriptional folding requires quantitative information on both RNA conformational transitions and the variable rate of RNA synthesis that paces their progression. Resolving this coupling requires the ability to preserve transient, non-equilibrium transcriptional and conformational states. Enabled by the single-step chemistry underpinning CoT-MaP, we simultaneously captured nascent transcript states and probed their conformations during active synthesis. Application of this method to two classical riboswitches under native transcription kinetics across varying transcription conditions revealed a unifying principle of co-transcriptional regulation: RNA harnesses the vectorial nature of transcription to encode dynamic folding pathways, regulatory structures, and ligand sensitivities.

Despite being classical model systems, CoT-MaP showed that co-transcriptional folding pathways of the fluoride and FMN riboswitches remain far richer than previously appreciated, resolving known features at unprecedented detail while uncovering hidden intermediates, pause-coupled transitions, and regulatory opportunities uniquely afforded by vectorial transcription. Intrinsic transcriptional pauses are known to emerge not only from sequence cues but also from nascent RNA structures.^12,41^ Here, we found that structure-dependent transcriptional pauses arising from nascent transcript folding within the RNA exit channel can be widespread, often coinciding with rapid hairpin formation immediately behind active RNAP. For most of these local folding events, neither the timing of transition nor the resulting structure changed substantially across transcription speeds, indicating that these hairpins fold faster than the range of bulk elongation rates examined and suggesting that hairpin-stabilized pausing can be more prevalent than currently recognized. In contrast to simple hairpins, more complex conformational changes, including ligand-dependent pseudoknot formation in the fluoride riboswitch and long-range tertiary contact formation in the FMN riboswitch, showed clear speed-dependent modulation in timing and pathway selection. Yet, to ensure robust ligand-dependent gene regulation, both riboswitches encode strategically positioned pause sites that buffer ligand-sensing windows and guide requisite conformational transitions, as exemplified by folding checkpoints that emerge after the synthesis of full-length aptamers but before their respective terminator formation. These findings suggest that structure-dependent pauses may constitute a broadly prevalent class of mechanistic checkpoints in co-transcriptional regulation, creating temporal windows for regulatory conformational redistribution that can now be examined more systematically using CoT-MaP.

This vectorial nature of transcription also creates unique regulatory and targeting opportunities. As demonstrated by the FMN riboswitch, the sequential emergence of RNA structures enables co-transcriptional selection,^6,8,9^ allowing a weak-affinity synthetic ligand WG3 to outcompete the high-affinity native ligand FMN for the same binding pocket by binding nascent intermediates approximately 24 nucleotides prior to the FMN-binding competent structure being fully formed. This early engagement of WG3 reshapes the downstream folding landscape and reverses the ultimate regulatory outcome. In contrast to conventional allostery,^50^ in which binding at one site influences a distal site through spatial communication, our results suggest a distinct mode of control that hinges on timing rather than distance. In this mechanism, the timing of ligand engagement during vectorial transcription couples the ligand-bound state to downstream RNA interactions, thereby directing information flow and regulatory function in the full-length RNA. More broadly, these findings suggest that co-transcriptional intervention may provide a strategy for manipulating RNA function by targeting transient intermediates during RNA synthesis that are inaccessible in the mature RNA. Rather than relying solely on higher-affinity binding to the fully formed structure, these approaches could exploit vulnerabilities that arise during RNA synthesis and redirect folding pathways before regulatory commitment.

The CoT-MaP strategy presented here is experimentally straightforward yet delivers rich spatial and temporal information. Enabled by the dual chemistry of a single reagent, CoT-MaP allows direct visualization of nascent RNA structures during active transcription with minimal inherent delay between transcript-state capture and RNA-conformation probing, providing a versatile and extensible platform for investigating co-transcriptional processes essential to biological function, including RNA–protein assembly and splicing, under native transcription conditions. Furthermore, CoT-MaP enables high-throughput screening for small molecules that stabilize kinetically trapped states or preempt competing interactions by selectively engaging transcriptional intermediates, offering a potent strategy for RNA-targeted intervention.

### Limitations of the Study

We establish CoT-MaP as a chemical strategy for visualizing co-transcriptional RNA folding with single-nucleotide conformational resolution and millisecond-scale temporal resolution matched to the polymerase elongation. However, several limitations remain. First, we used a limited number of riboswitches for the initial applications and as a proof-of-principle demonstration of CoT-MaP. While these riboswitches provide powerful model systems for linking co-transcriptional folding trajectories to direct regulatory outcomes, transcription-coupled folding pathway selection is likely to affect many other RNA processes, including viral RNA folding, pre-mRNA splicing, and RNA – protein assembly. Second, the current implementation of CoT-MaP relies on Illumina next-generation sequencing, which constrains the length of individual RNA molecules that can be analyzed. Since the key innovation of CoT-MaP is the chemical capture and modification of nascent RNA states, the readout could in principle be adapted to other sequencing platforms, such as nanopore sequencing, to enable applications to longer RNAs. Third, CoT-MaP provides a nucleotide-resolution blueprint of co-transcriptional folding pathways; however, conformational kinetics of individual functional folding intermediates remain incompletely defined. Future integration of quantitative biophysical measurements, structural characterization, and computational modeling will be important for defining the folding pathways with sufficient detail to enable quantitative understanding and prediction of regulatory outcomes. Fourth, our applications of CoT-MaP were performed under defined *in vitro* transcription conditions. While this design allowed direct control of elongation rate, ligand content, and transcriptional context, future development of its cellular implementations will be important for determining how co-transcriptional folding pathways are shaped by the complex cellular environment, including native transcriptional regulation, RNA-binding proteins, and RNA processing. Extending CoT-MaP to cells would further enable direct assessment of how transcription-coupled folding pathway selection contributes to cellular RNA function and regulatory outcomes. Nevertheless, by accurately capturing nascent RNA states and simultaneously labeling their conformations, this study demonstrates the importance of the interplay between transcription kinetics and intra-RNA interactions, and provides a conceptual and experimental framework for studying how transcription kinetics and RNA dynamics shape RNA structure and regulatory function.

## STAR METHODS

Detailed methods are provided in the online version of this paper and include the following:

- KEY RESOURCES TABLE
- RESOURCE AVAILABILITY

`o` Lead contact
`o` Data and code availability

### • METHOD DETAILS

`o` NMR spectroscopy
`o` Ion exchange chromatography
`o` Relative reaction rate simulation
`o` Single-round i*n vitro* transcription assay
`o` Transcription resuscitation experiment
`o` Co-transcriptional chemical probing by TMO
`o` 3’ adapter preparation and ligation
`o` Reverse transcription for mutational profiling
`o` Library preparation and sequencing
`o` HTS data preparation
`o` Read processing and reactivity calculation
`o` Secondary structure calculation
`o` Transcription simulation

### SUPPLEMENTAL INFORMATION

Supplemental information can be found in the online version of the paper.

## ACKNOWLEDGEMENTS

We thank members of the Zhang lab for critical comments and S. Parnham for maintaining the UNC Biomolecular NMR Laboratory Core Facility, supported by the University Cancer Research Fund and Comprehensive Cancer Center Core Support grant (P30-CA016086). We thank the UNC High Throughput Sequencing Facility, supported by the University Cancer Research Fund and Comprehensive Cancer Center Core Support grant (P30-CA016086) and the UNC Center for Mental Health and Susceptibility grant (P30-ES010126). We thank Merck & Co., Inc. for their generous gift of WG3. This work is supported by start-up fund from the University of North Carolina at Chapel Hill and NIH grants R01GM114432 to Q.Z. and R35GM122532 to K.M.W.

## AUTHOR CONTRIBUTIONS

Q.Z. conceived the project. Q.Z. and K.M.W. supervised the studies. E.M.F. performed the experiments. E.M.F., P.S.I., and Q.Z. analyzed the data. P.S.I., R.D.T., and J.E.E. contributed reagents. E.M.F., K.M.W., and Q.Z. wrote the manuscript with contributions from all co-authors.

## STAR METHODS

### KEY RESOURCES TABLE

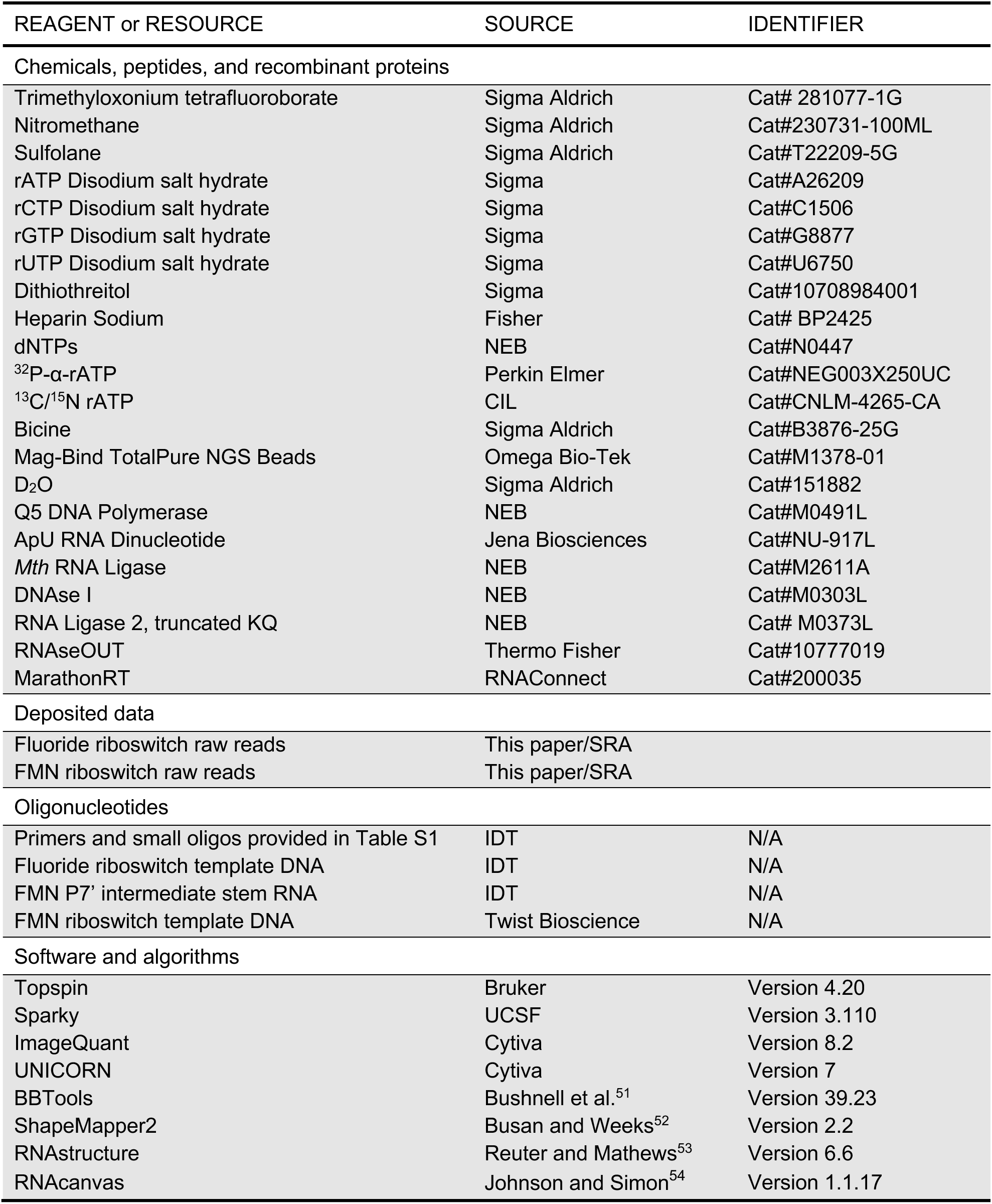

| REAGENT or RESOURCE | SOURCE | IDENTIFIER |
|---|---|---|
| Chemicals, peptides, and recombinant proteins |  |  |
| Trimethyloxonium tetrafluoroborate | Sigma Aldrich | Cat# 281077-1G |
| Nitromethane | Sigma Aldrich | Cat#230731-100ML |
| Sulfolane | Sigma Aldrich | Cat#T22209-5G |
| rATP Disodium salt hydrate | Sigma | Cat#A26209 |
| rCTP Disodium salt hydrate | Sigma | Cat#C1506 |
| rGTP Disodium salt hydrate | Sigma | Cat#G8877 |
| rUTP Disodium salt hydrate | Sigma | Cat#U6750 |
| Dithiothreitol | Sigma | Cat#10708984001 |
| Heparin Sodium | Fisher | Cat# BP2425 |
| dNTPs | NEB | Cat#N0447 |
| <sup>32</sup>P-α-rATP | Perkin Elmer | Cat#NEG003X250UC |
| <sup>13</sup>C/<sup>15</sup>N rATP | CIL | Cat#CNLM-4265-CA |
| Bicine | Sigma Aldrich | Cat#B3876-25G |
| Mag-Bind TotalPure NGS Beads | Omega Bio-Tek | Cat#M1378-01 |
| D<sub>2</sub>O | Sigma Aldrich | Cat#151882 |
| Q5 DNA Polymerase | NEB | Cat#M0491L |
| ApU RNA Dinucleotide | Jena Biosciences | Cat#NU-917L |
| *Mth* RNA Ligase | NEB | Cat#M2611A |
| DNAse I | NEB | Cat#M0303L |
| RNA Ligase 2, truncated KQ | NEB | Cat# M0373L |
| RNAseOUT | Thermo Fisher | Cat#10777019 |
| MarathonRT | RNAConnect | Cat#200035 |
| Deposited data |  |  |
| Fluoride riboswitch raw reads | This paper/SRA |  |
| FMN riboswitch raw reads | This paper/SRA |  |
| Oligonucleotides |  |  |
| Primers and small oligos provided in Table S1 | IDT | N/A |
| Fluoride riboswitch template DNA | IDT | N/A |
| FMN P7’ intermediate stem RNA | IDT | N/A |
| FMN riboswitch template DNA | Twist Bioscience | N/A |
| Software and algorithms |  |  |
| Topspin | Bruker | Version 4.20 |
| Sparky | UCSF | Version 3.110 |
| ImageQuant | Cytiva | Version 8.2 |
| UNICORN | Cytiva | Version 7 |
| BBTools | Bushnell et al.<sup>51</sup> | Version 39.23 |
| ShapeMapper2 | Busan and Weeks<sup>52</sup> | Version 2.2 |
| RNAstructure | Reuter and Mathews<sup>53</sup> | Version 6.6 |
| RNAcanvas | Johnson and Simon<sup>54</sup> | Version 1.1.17 |

### RESOURCE AVAILABILITY

#### Lead contact

Further information and requests for resources and reagents should be directed to and will be fulfilled by the lead contact, Qi Zhang.

#### Data and code availability

All sequencing data and any relevant code are available by request from corresponding authors.

### METHOD DETAILS

#### NMR Spectroscopy

To generate TMO-modified rATP samples, 270 µL of 2 mM and 20 mM ^13^C/^15^N-labeled rATP (Cambridge Isotope Laboratories) in 300 mM bicine (pH 8.3) was added to 30 µL of 1 M TMO dissolved in N/S at 25 °C. As a control, 270 µL of 300 mM bicine was similarly added to 30 µL of 1 M TMO but allowed to hydrolyze for 2 mins before adding rATP to 20 mM. Each sample received 15 µL of D_2_O for locking and was placed in a 3mm NMR tube. ^31^P NMR and ^1^H-^13^C NMR experiments were carried out at 298 K on a Bruker Avance III HD 500 MHz spectrometer equipped with a QCI H & F P/C/N-D 5 mm CryoProbe. The 2D ^1^H-^13^C HSQC spectrum was collected using a ^13^C/^15^N-labeled ATP sample prepared identically to the 20 mM condition described above. The sample for the P7’ intermediate stem was purchased from IDT, purified with a 5-mL Hi-Trap Q anion-exchange column (Cytiva) and exchanged initially into H_2_O using 10 kDa MWCO Amicon filtration units (Millipore). Sample was further buffer exchanged into 10 mM sodium phosphate (pH 6.7), 50 mM KCl, and 50 µM EDTA, and concentrated to 0.66 mM in 300 µL to which D_2_O was added to 5% v/v. 1D ^1^H and 2D ^1^H-^1^H NOESY spectra were collected at 278 K on a Bruker Avance III 600 MHz NMR spectrometer equipped with a 5mm triple-resonance (TCI) cryogenic probe. Spectra were visualized and processed using TopSpin 4.2.0. and Sparky 3.110. (University of California, San Francisco, CA). 1D ^31^P spectra were first processed in TopSpin 4.2.0 and then fit to a composite Lorentzian line shape to deconvolute overlapping peaks and to calculate component integrals using an in-house python script.

#### Ion Exchange chromatography

TMO-modified rATP samples were prepared under similar conditions as the NMR samples, except that natural, non-^13^C/^15^N-labeled rATP (Sigma-Aldrich) was used and volumes were scaled such that the absolute mass of loaded rATP is constant at 2 µmoles except for the 50 mM condition in which 10 µmoles were loaded. Reaction products were analyzed and purified by ion exchange chromatography on a HiTrap DEAE column (Cytiva) using an ÄKTA go purification system (Cytiva). Products were eluted along a gradient spanning 10 mM to 2 M ammonium acetate (pH 7.0). Data were processed and analyzed using UNICORN 7 (Cytiva) and plotted using a python script. Selected fractions from the 50 mM rATP reaction condition corresponding to the peak containing rATP and/or singly-methylated rATP were pooled together, lyophilized, and reconstituted in a 200 mL volume mimicking solution conditions after TMO probing for further 1D ^31^P NMR analysis as described above.

#### Relative Reaction Rate Simulation

To estimate the rate of phosphate methylation by TMO relative to its competing hydrolysis for the transcriptional quenching, reactions were modeled using the following system of ordinary differential equations (ODEs),

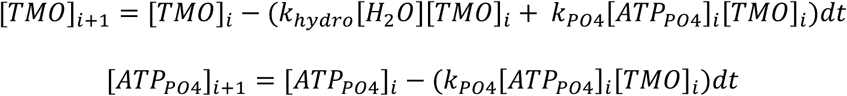

where *k_PO4_* is the fitted reaction rate for TMO to methylate a single phosphate. 1D ^31^P NMR and ion exchange chromatography traces indicate total depletion and multi-methylation of rNTP at sub-millimolar concentrations. Hence, phosphate methylation of 100 µM rNTPs with 100 mM TMO was simulated for depleting 300 µM phosphate to 100 pM within mixing times of 0.5, 1.0, and 1.5 seconds associated with comparable transcription quenching. 2D ^1^H-^13^C HSQC showed that only 4.4% of 20 mM rATP was methylated at its base position with 100 mM TMO, indicating the concurrent nucleobase methylation does not significantly alter the amount of TMO available for phosphate methylation and is therefore not considered in ODE simulations.

#### Single-Round *In Vitro* Transcription Assay

All DNA and RNA oligomers (Table S1) were purchased from IDT. Prior to transcription elongation complex (TEC) formation, DNA templates for in vitro transcription were amplified by PCR and purified with Omega Mag Bind Beads. Single-Round transcription assays were performed as adapted from previously described methods.^38,40^ Synchronized TEC were formed in 60 µL solution containing 18.75 µM DNA Template, 20 mM Tris-HCL (pH 8.0), 20 mM NaCl, 5 mM MgCl2, 5% glycerol, 100 µM EDTA, 100 µM DTT, 150 µM ApU, 2.5 µM GTP, 2.5 µM UTP, 1µM ATP, trace a-32P labeled ATP, and 1 U of RNAseOUT upon adding 1 U of E. coli RNA polymerase holoenzyme. Mixture was gently mixed by pipetting and incubated at 30 °C for 10 mins to form paused TEC. Next, 12 µL of O26 solution (6 µM O26 oligo, 20 mM Tris-HCL (pH 8.0), 20 mM NaCl, and 17 mM MgCl2) was added to 60 µL of paused TEC, gently mixed, and incubated at room temperature for 5 mins. Synchronized transcription was initiated by adding 5 µL of O26 oligo hybridized TEC to 2 µL of chase buffer containing equimolar NTPs, and allowed to transcribe for the specified duration prior to quenching. Transcriptional conditions and the corresponding chase buffers are listed in Table S2. Quenching was accomplished either by adding 7 µL of Stop buffer (95% formamide, 30 mM EDTA, and trace amounts of bromophenol blue and xylene cyanol) or by chemical probing (spike in 300 mM Bicine, pH 8.0, quickly followed by addition of 100 mM TMO in N/S, 170 mM DMS in ethanol, or just N/S). Samples quenched by chemical probing were buffer exchanged into water by Amicon filtration units to desalt and concentrated to about 20 µL). Samples were heated to 95 °C for at least 2 mins and subjected to PAGE. Gels were visualized by phosphorimaging using ImageQuant.

#### Transcription Resuscitation Experiment

To test TMO’s quench mechanism by rNTP depletion, O26 oligo hybridized TECs were formed on a fluoride riboswitch template, and synchronized transcription was initiated with 3 µM rNTP and 10 mM NaF. TECs were allowed to transcribe for 1 min. From this solution, 18 µL were added to 6.8 µL of 300 mM bicine, pH 8.0, pumped once to mix, then 18 µL of this solution was immediately added to 2 µL of solvent (N/S) or 1 M TMO (in N/S). Samples were incubated at 30 °C for 1 min. Half of the TMO-treated samples were treated with 5 µL of resuscitation mixture (5 mM rNTP, 5 mM MgCl_2_) and mixed by pipetting. All samples were incubated at 30 °C for 15 mins, then buffer exchanged by Amicon filtration units, concentrated, heat denatured, subjected to PAGE, and visualized as described above.

#### Co-transcriptional Chemical Probing by TMO

TEC assembly and synchronized in vitro transcription were accomplished essentially as described above for single-round transcription assays except no radiolabeled ATP was used. Briefly, 30 µL of paused TEC was formed at 30 °C for 10 mins, hybridized with 6 µL of O26 oligo solution at room temperature for 5 mins. From this mixture, 35 µL of O26 hybridized TEC was added to 14 µL of chase solution to initiate transcription. At the specified time after initiation, each sample was rapidly spike buffered by adding 45 µL of initiated TEC solution to 13.15 µL of 1.5 M bicine (pH 8.0), pipetting down and up twice. Immediately afterwards, 45 µL of buffered TEC solution is plunged into 5 µL of 1M TMO— prepared fresh as described previously—and pipetted rapidly to mix. Reactions were left to incubate at 30 °C for at least 1 min to allow TMO to halt transcription, probe RNA, and auto-quench. Samples were buffer exchanged with an Amicon centrifugation filter unit (10 MWCO for fluoride riboswitch, 30 MWCO for FMN) into water.

#### 3’ Adapter Preparation and Ligation

A 27-nt RNA 3’ adapter with 5’ phosphate and a 3’ 2,3-dideoxycytosine was 5’ adenylated using Mth RNA ligase (NEB). Briefly, a 200 µL adenylation reaction was prepared with 1 µmole of RNA adapter per manufacturer’s protocol, incubated at 65 °C for 1 hour and heat-inactivated at 85 °C for 5 mins. Adenylated RNA 3’ adapter was exchanged into water by 3 kDa MWCO Amicon centrifugation filters, concentrated to 6 µM stocks, and stored in -20 °C. Probed TEC RNA samples were treated with DNAse I (NEB) per the manufacturer’s protocol. RNA samples were buffer exchanged and concentrated to ∼20 µL. Of this solution, 9 µL was added to 2 µL of 10x RNA ligase buffer, 2 µL of 6 µM adenylated RNA 3’ adapter, 6 µL of 50% W/V PEG 8000, 0.5 µL of RNAseOUT, and 0.5 µL of RNA ligase truncKQ (NEB). Samples were incubated at room temperature overnight, heat inactivated by incubated at 65 °C for 5 mins, buffer exchanged into water as similarly detailed above, and concentrated to ∼20 µL.

#### Reverse Transcription for Mutational Profiling

Per chemical probing sample, 7 µL of ligated RNA were added to 2 µL of 10 mM dNTPs and 1 µL of 4 µM reverse transcription primer, and incubated at 65 °C for 5 mins followed immediately by 2 mins on ice. To each sample, 9 µL of 2.22x mutational profiling buffer (111 mM Tris at pH 8.0, 444 mM KCl, 45% glycerol, 11.1 mM DTT, 2.22 mM MnCl2), incubated at room temperature for 2 mins. Prior to addition, 20 U/µL MarathonRT (Kerafast) was mixed 1:1 with 50% glycerol, and 1 µL of this mixture was added to each reverse transcription reaction, mixed, and subject to the temperature program of 25 °C for 10 mins, 42 °C for 90 mins, 10 x [50 °C for 2 mins, 42 °C for 2 mins], and 72 °C for 10 mins. Resulting cDNAs were purified as described above, using 30 kDa MWCO for both fluoride and FMN riboswitch samples, and concentrated to ∼20 µL.

#### Library Preparation and Sequencing

As described previously, cDNA libraries were prepared for sequencing using a two-step PCR method. Briefly, 5 µL of purified cDNA was added to a 50 µL Q5 DNA polymerase (NEB) PCR reaction using the manufacturer’s protocol using step 1 primers (Table S1) according to the temperature program: 98 °C for 30 s, 15 x [98 °C for 5 s, 63 °C for 20 s, 72 °C for 20 s], and 72°C for 2 min. PCR products were purified by magnetic bead (Omega Mag-Bind beads) and eluted in 40 µL. From this purified step 1 product, 5 µL were used in a subsequent PCR reaction with condition-specific 3’ primers and a universal 5’ step 2 primer, and subject to the temperature program: 98 °C for 30 s, 15 x [98 °C for 5 s, 68 °C for 20 s, 72 °C for 20 s], and 72°C for 2 min. PCR products were purified by bead as described above, pooled in equimolar ratios, and sequenced with either half of the recommended loading concentration (fluoride riboswitch) or ¾ of the recommended loading concentration (FMN riboswitch) with a 20-40% PhiX spike in on Illumina MiSeq or NextSeq 2×150 paired-end read kits.

#### HTS Data Preparation

Reads corresponding to each condition were demultiplexed according to their unique Step 2 PCR 3’ primer. Paired-end reads per sample condition were merged using BBmerge with default settings.^51^ Per condition, reads were parsed into independent fastq files for each transcript using a unique identifier consisting of the last 8 (fluoride) or 10 (FMN) nucleotides of that transcript and the first 5 nucleotides of the 3’ adapter. Next, as similarly described,^29^ singular fastq files of transcript *i* were concatenated with fastq files of transcripts (*i*-1) and (*i*+1) to bridge transcript gaps and smooth reactivity profiles across transcripts.

#### Read Processing and Reactivity Calculation

Per transcript mutation profiles for each TMO modified condition were calculated in parallel using a common unmodified set per template construct. This unmodified set was derived from several different time points and transcription conditions per construct to ensure blanket coverage across the transcriptional coordinate. ShapeMapper2 was used to perform reactivity calculations with the minimum depth set to 500 and the minimum mutation distance set to 1.^52^ Output files detailing per transcript mutation profiles were collected within each sample condition and collected sequentially into matrix form. Negative mutation rates relative to the unmodified set were set to 0. Values for normalizing individual A, G, C, and U mutation rates were calculated similarly as described^55^ but over the entirety of transcript space for each transcription condition. Normalization values per replicate for the fluoride and FMN riboswitches are described in Tables S3 and S4, respectively. Normalized read depth profiles were created using the mode of effective read depth within each transcript, normalizing over the entirety of that sample condition. A python script capable of automating reactivity matrix building, normalization, and plotting is available upon request.

#### Secondary Structure Calculation

Secondary structure models were created using RNAstructure.^53^ Informed folds were generated with normalized reactivities per transcript using either the *ShapeKnots* (for the fluoride riboswitch) or *Fold* (FMN riboswitch) commands in conjunction with the *-dms* option and the normalized TMO reactivities. Secondary structure of TEN200 under fast transcription was elicited by restricting base pairing to nucleotides within a 100-nt window using the option -*md 100*. Lowest energy outputs were converted to dot-bracket notation and visualized using RNAcanvas.^54^

#### Transcription Simulation

The kinetic scheme for modeling transcription regulation by the fluoride riboswitch was performed as described previously.^38^ Briefly, the scheme entails a sensing stage (*dt_1_*) and a communication stage (*dt_2_*). In the sensing stage, only the aptamer has been transcribed and folded so far while the terminator hairpin is still being synthesized. Here, the aptamer is allowed to undergo conformational and ligand binding processes described by the following kinetic equations:

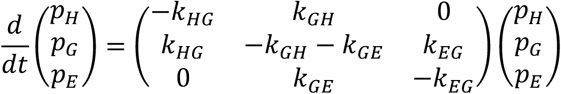

where *p_H_* is the ligand bound population, *p_G_* is the *apo* ground state population, *p_E_* is the *apo* excited state population, and *k_ij_* is the exchange rate between states *i* and *j*. All exchange rates used here are the same as those determined and implemented previously. Initial conditions are set such that *p_H_* = *p_E_* = 0 and *p_G_* = 1. The time window allotted to *dt_1_* is determined by polymerase speed, set to 20 nt/s, and the effective distance, which is set to 21 nt for WT to 2 nt for A46U U63A mutant.

The next phase of the simulation accounts for when the polymerase has reached the poly-U pause and allows communication between the aptamer and terminator hairpin, described by the following system of equations:

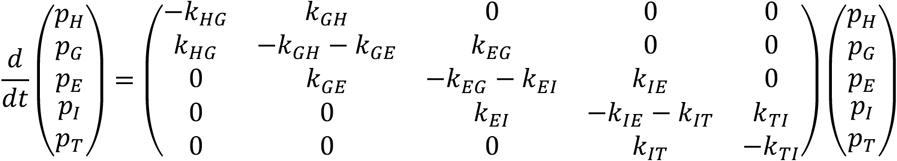

where *p_I_* and *p_T_* refer to partial terminator intermediate and terminated states, respectively, with related constants named as described above. The time allotted for this phase was varied from 2 to 75 s to mimic the rNTP concentration dependence in end-point single-round transcription assays. Initial conditions for this stage are set to the resulting conditions from the prior stage. Analyses and simulations were performed using in-house MATLAB and python scripts.

## REFERENCES

1. Cruz, J.A., and Westhof, E. (2009). The dynamic landscapes of RNA architecture. Cell 136, 604–609. 10.1016/j.cell.2009.02.003.

2. Ganser, L.R., Kelly, M.L., Herschlag, D., and Al-Hashimi, H.M. (2019). The roles of structural dynamics in the cellular functions of RNAs. Nat. Rev. Mol. Cell Biol. 20, 474–489. 10.1038/s41580-019-0136-0.

3. Boyle, J., Robillard, G.T., and Kim, S.H. (1980). Sequential folding of transfer RNA. A nuclear magnetic resonance study of successively longer tRNA fragments with a common 5’ end. J. Mol. Biol. 139, 601–625. 10.1016/0022-2836(80)90051-0.

4. Nussinov, R., and Tinoco, I., Jr. (1981). Sequential folding of a messenger RNA molecule. J. Mol. Biol. 151, 519–533. 10.1016/0022-2836(81)90008-5.

5. Kramer, F.R., and Mills, D.R. (1981). Secondary structure formation during RNA synthesis. Nucleic Acids Res. 9, 5109–5124. 10.1093/nar/9.19.5109.

6. Pan, T., and Sosnick, T. (2006). RNA folding during transcription. Annu. Rev. Biophys. Biomol. Struct. 35, 161–175. 10.1146/annurev.biophys.35.040405.102053.

7. Lai, D., Proctor, J.R., and Meyer, I.M. (2013). On the importance of cotranscriptional RNA structure formation. RNA 19, 1461–1473. 10.1261/rna.037390.112.

8. Bentley, D.L. (2014). Coupling mRNA processing with transcription in time and space. Nat. Rev. Genet. 15, 163–175. 10.1038/nrg3662.

9. Shine, M., Gordon, J., Scharfen, L., Zigackova, D., Herzel, L., and Neugebauer, K.M. (2024). Co-transcriptional gene regulation in eukaryotes and prokaryotes. Nat. Rev. Mol. Cell Biol. 25, 534–554. 10.1038/s41580-024-00706-2.

10. Chauvier, A., and Walter, N.G. (2024). Regulation of bacterial gene expression by non-coding RNA: It is all about time! Cell Chem. Biol. 31, 71–85. 10.1016/j.chembiol.2023.12.011.

11. Merens, H.E., Choquet, K., Baxter-Koenigs, A.R., and Churchman, L.S. (2024). Timing is everything: advances in quantifying splicing kinetics. Trends Cell Biol. 34, 968–981. 10.1016/j.tcb.2024.03.007.

12. Zhang, J., and Landick, R. (2016). A two-way street: regulatory interplay between RNA polymerase and nascent RNA structure. Trends Biochem. Sci. 41, 293–310. 10.1016/j.tibs.2015.12.009.

13. Saldi, T., Fong, N., and Bentley, D.L. (2018). Transcription elongation rate affects nascent histone pre-mRNA folding and 3’ end processing. Genes Dev. 32, 297–308. 10.1101/gad.310896.117.

14. Wong, T.N., Sosnick, T.R., and Pan, T. (2007). Folding of noncoding RNAs during transcription facilitated by pausing-induced nonnative structures. Proc. Natl. Acad. Sci. U.S.A. 104, 17995–18000. 10.1073/pnas.0705038104.

15. Greenleaf, W.J., Frieda, K.L., Foster, D.A., Woodside, M.T., and Block, S.M. (2008). Direct observation of hierarchical folding in single riboswitch aptamers. Science 319, 630–633. 10.1126/science.1151298.

16. Frieda, K.L., and Block, S.M. (2012). Direct observation of cotranscriptional folding in an adenine riboswitch. Science 338, 397–400. 10.1126/science.1225722.

17. Widom, J.R., Nedialkov, Y.A., Rai, V., Hayes, R.L., Brooks, C.L., 3rd, Artsimovitch, I., and Walter, N.G. (2018). Ligand modulates cross-coupling between riboswitch folding and transcriptional pausing. Mol. Cell 72, 541–552 e546. 10.1016/j.molcel.2018.08.046.

18. Hua, B., Panja, S., Wang, Y., Woodson, S.A., and Ha, T. (2018). Mimicking co-transcriptional RNA folding using a superhelicase. J. Am. Chem. Soc. 140, 10067–10070. 10.1021/jacs.8b03784.

19. Uhm, H., Kang, W., Ha, K.S., Kang, C., and Hohng, S. (2018). Single-molecule FRET studies on the cotranscriptional folding of a thiamine pyrophosphate riboswitch. Proc. Natl. Acad. Sci. U.S.A. 115, 331–336. 10.1073/pnas.1712983115.

20. Duss, O., Stepanyuk, G.A., Puglisi, J.D., and Williamson, J.R. (2019). Transient protein-rNA interactions guide nascent ribosomal RNA folding. Cell 179, 1357–1369. 10.1016/j.cell.2019.10.035.

21. Rodgers, M.L., and Woodson, S.A. (2019). Transcription increases the cooperativity of ribonucleoprotein assembly. Cell 179, 1370–1381. 10.1016/j.cell.2019.11.007.

22. Mitra, J., and Ha, T. (2019). Nanomechanics and co-transcriptional folding of Spinach and Mango. Nat. Commun. 10, 4318. 10.1038/s41467-019-12299-y.

23. Fukuda, S., Yan, S., Komi, Y., Sun, M., Gabizon, R., and Bustamante, C. (2020). The biogenesis of SRP RNA is modulated by an RNA folding intermediate attained during transcription. Mol. Cell 77, 241–250. 10.1016/j.molcel.2019.10.006.

24. Chauvier, A., St-Pierre, P., Nadon, J.F., Hien, E.D.M., Perez-Gonzalez, C., Eschbach, S.H., Lamontagne, A.M., Penedo, J.C., and Lafontaine, D.A. (2021). Monitoring RNA dynamics in native transcriptional complexes. Proc. Natl. Acad. Sci. U.S.A. 118. 10.1073/pnas.2106564118.

25. Watters, K.E., Strobel, E.J., Yu, A.M., Lis, J.T., and Lucks, J.B. (2016). Cotranscriptional folding of a riboswitch at nucleotide resolution. Nat. Struct. Mol. Biol. 23, 1124–1131. 10.1038/nsmb.3316.

26. Incarnato, D., Morandi, E., Anselmi, F., Simon, L.M., Basile, G., and Oliviero, S. (2017). In vivo probing of nascent RNA structures reveals principles of cotranscriptional folding. Nucleic Acids Res 45, 9716–9725. 10.1093/nar/gkx617.

27. Strobel, E.J., Cheng, L., Berman, K.E., Carlson, P.D., and Lucks, J.B. (2019). A ligand-gated strand displacement mechanism for ZTP riboswitch transcription control. Nat. Chem. Biol. 15, 1067–1076. 10.1038/s41589-019-0382-7.

28. Yu, A.M., Gasper, P.M., Cheng, L., Lai, L.B., Kaur, S., Gopalan, V., Chen, A.A., and Lucks, J.B. (2021). Computationally reconstructing cotranscriptional RNA folding from experimental data reveals rearrangement of non-native folding intermediates. Mol. Cell 81, 870–883 e810. 10.1016/j.molcel.2020.12.017.

29. Szyjka, C.E., and Strobel, E.J. (2023). Observation of coordinated RNA folding events by systematic cotranscriptional RNA structure probing. Nat. Commun. 14, 7839. 10.1038/s41467-023-43395-9.

30. Szyjka, C.E., Kelly, S.L., and Strobel, E.J. (2025). Sequential structure probing of cotranscriptional RNA folding intermediates. Nat. Commun. 16, 5085. 10.1038/s41467-025-60425-w.

31. Kelly, S.L., and Strobel, E.J. (2025). Systematic analysis of cotranscriptional RNA folding using transcription elongation complex display. Nat. Commun. 16, 2350. 10.1038/s41467-025-57415-3.

32. Scharfen, L., Vock, I.W., Simon, M.D., and Neugebauer, K.M. (2025). Rapid folding of nascent RNA regulates eukaryotic RNA biogenesis. Mol. Cell 85, 1561–1574 e1565. 10.1016/j.molcel.2025.02.025.

33. Ehrhardt, J.E., and Weeks, K.M. (2020). Time-resolved, single-molecule, correlated chemical probing of RNA. J. Am. Chem. Soc. 142, 18735–18740. 10.1021/jacs.0c06221.

34. Siegfried, N.A., Busan, S., Rice, G.M., Nelson, J.A., and Weeks, K.M. (2014). RNA motif discovery by SHAPE and mutational profiling (SHAPE-MaP). Nat. Methods 11, 959–965. 10.1038/nmeth.3029.

35. You, L., Omollo, E.O., Yu, C., Mooney, R.A., Shi, J., Shen, L., Wu, X., Wen, A., He, D., Zeng, Y., et al. (2023). Structural basis for intrinsic transcription termination. Nature 613, 783–789. 10.1038/s41586-022-05604-1.

36. Churchman, L.S., and Weissman, J.S. (2011). Nascent transcript sequencing visualizes transcription at nucleotide resolution. Nature 469, 368–373. 10.1038/nature09652.

37. Baker, J.L., Sudarsan, N., Weinberg, Z., Roth, A., Stockbridge, R.B., and Breaker, R.R. (2012). Widespread genetic switches and toxicity resistance proteins for fluoride. Science 335, 233–235. 10.1126/science.1215063.

38. Zhao, B., Guffy, S.L., Williams, B., and Zhang, Q. (2017). An excited state underlies gene regulation of a transcriptional riboswitch. Nat. Chem. Biol. 13, 968–974. 10.1038/nchembio.2427.

39. Ren, A., Rajashankar, K.R., and Patel, D.J. (2012). Fluoride ion encapsulation by Mg2+ ions and phosphates in a fluoride riboswitch. Nature 486, 85–89. 10.1038/nature11152.

40. Landick, R., Wang, D., and Chan, C.L. (1996). Quantitative analysis of transcriptional pausing by Escherichia coli RNA polymerase: his leader pause site as paradigm. Methods Enzymol. 274, 334–353. 10.1016/s0076-6879(96)74029-6.

41. Artsimovitch, I., and Landick, R. (2000). Pausing by bacterial RNA polymerase is mediated by mechanistically distinct classes of signals. Proc. Natl. Acad. Sci. U.S.A. 97, 7090–7095. 10.1073/pnas.97.13.7090.

42. Winkler, W.C., Cohen-Chalamish, S., and Breaker, R.R. (2002). An mRNA structure that controls gene expression by binding FMN. Proc. Natl. Acad. Sci. U.S.A. 99, 15908–15913. 10.1073/pnas.212628899.

43. Serganov, A., Huang, L., and Patel, D.J. (2009). Coenzyme recognition and gene regulation by a flavin mononucleotide riboswitch. Nature 458, 233–237. 10.1038/nature07642.

44. Vicens, Q., Mondragon, E., and Batey, R.T. (2011). Molecular sensing by the aptamer domain of the FMN riboswitch: a general model for ligand binding by conformational selection. Nucleic Acids Res. 39, 8586–8598. 10.1093/nar/gkr565.

45. Wickiser, J.K., Winkler, W.C., Breaker, R.R., and Crothers, D.M. (2005). The speed of RNA transcription and metabolite binding kinetics operate an FMN riboswitch. Mol. Cell 18, 49–60. 10.1016/j.molcel.2005.02.032.

46. Howe, J.A., Wang, H., Fischmann, T.O., Balibar, C.J., Xiao, L., Galgoci, A.M., Malinverni, J.C., Mayhood, T., Villafania, A., Nahvi, A., et al. (2015). Selective small-molecule inhibition of an RNA structural element. Nature 526, 672–677. 10.1038/nature15542.

47. Rizvi, N.F., Howe, J.A., Nahvi, A., Klein, D.J., Fischmann, T.O., Kim, H.Y., McCoy, M.A., Walker, S.S., Hruza, A., Richards, M.P., et al. (2018). Discovery of selective RNA-binding small molecules by affinity-selection mass spectrometry. ACS Chem. Biol. 13, 820–831. 10.1021/acschembio.7b01013.

48. Blount, K.F., Megyola, C., Plummer, M., Osterman, D., O’Connell, T., Aristoff, P., Quinn, C., Chrusciel, R.A., Poel, T.J., Schostarez, H.J., et al. (2015). Novel riboswitch-binding flavin analog that protects mice against Clostridium difficile infection without inhibiting cecal flora. Antimicrob. Agents Chemother. 59, 5736–5746. 10.1128/AAC.01282-15.

49. Vicens, Q., Mondragon, E., Reyes, F.E., Coish, P., Aristoff, P., Berman, J., Kaur, H., Kells, K.W., Wickens, P., Wilson, J., et al. (2018). Structure-activity relationship of flavin analogues that target the flavin mononucleotide riboswitch. ACS Chem. Biol. 13, 2908–2919. 10.1021/acschembio.8b00533.

50. Motlagh, H.N., Wrabl, J.O., Li, J., and Hilser, V.J. (2014). The ensemble nature of allostery. Nature 508, 331–339. 10.1038/nature13001.

51. Bushnell, B., Rood, J., and Singer, E. (2017). BBMerge - Accurate paired shotgun read merging via overlap. PloS One 12, e0185056. 10.1371/journal.pone.0185056.

52. Busan, S., and Weeks, K.M. (2018). Accurate detection of chemical modifications in RNA by mutational profiling (MaP) with ShapeMapper 2. RNA 24, 143–148. 10.1261/rna.061945.117.

53. Reuter, J.S., and Mathews, D.H. (2010). RNAstructure: software for RNA secondary structure prediction and analysis. BMC Bioinformatics 11, 129. 10.1186/1471-2105-11-129.

54. Johnson, P.Z., and Simon, A.E. (2023). RNAcanvas: interactive drawing and exploration of nucleic acid structures. Nucleic Acids Res. 51, W501–W508. 10.1093/nar/gkad302.

55. Mustoe, A.M., Lama, N.N., Irving, P.S., Olson, S.W., and Weeks, K.M. (2019). RNA base-pairing complexity in living cells visualized by correlated chemical probing. Proc. Natl. Acad. Sci. U.S.A. 116, 24574–24582. 10.1073/pnas.1905491116.

