## Supplemental information for "Spatial and Temporal Visualization of Nascent RNA Folding"

### SUPPLEMENTAL FIGURES

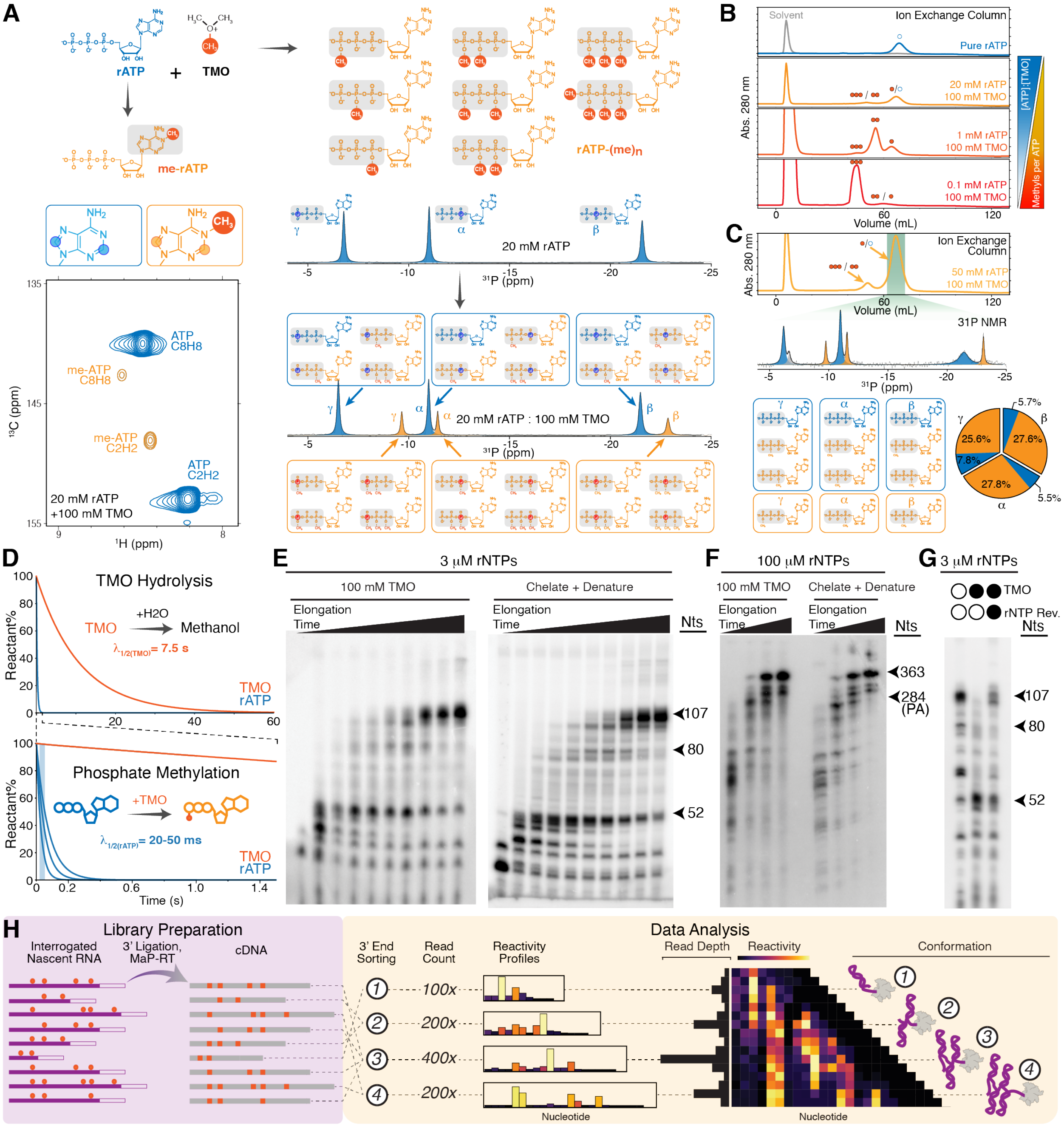



**Figure S1. Transcriptional quenching by TMO, related to Figure 1**

(A) TMO-mediated methylation patterns of rATP’s base (me-rATP) and phosphoryl groups (single and multiple methylations as rATP-me and rATP-$(me)_n$, respectively). Shown are 2D $^1H$-$^{13}C$ HSQC and 1D $^{31}P$ NMR spectra of 20 mM rATP reacted with 100 mM TMO. Peaks for non-methylated and methylated rATP signals are highlighted in blue and orange, respectively, with contributing chemical species grouped accordingly.

(B) TMO-dependent methylation of rATP by ion exchange chromatography. Shown are profiles for free rATP and 20 mM, 1 mM, and 0.1 mM rATP upon addition of 100 mM TMO. Peaks for non-methylated, mono-methylated, and poly-methylated rATPs are highlighted.

(C) $^{31}P$ NMR analysis of the elution fraction from ion exchange chromatography of the reaction of 50 mM rATP with 100 mM TMO. Shown are estimated percentages of non-methylated and mono-methylated rATPs of the reaction.

(D) Ordinary differential equation (ODE) simulation of TMO methylation of rATP phosphoryl groups with concurrent TMO hydrolysis. Shown are the estimated half-lives of TMO-mediated rATP methylation based on the 0.5-1.5 s mixing time associated with comparable transcription quenching by chelator/chemical denaturation and TMO (E and F).

(E) Comparison of transcription quench efficacy by either TMO or excess divalent cation chelator and chemical denaturation on the fluoride riboswitch with 3 μM rNTPs and without fluoride. The time of addition post-initiation are 0, 15, 30, 45, 60, 90, 120, 240, 480, and 900 seconds.

(F) Comparison of quench efficacy on the FMN riboswitch with 100 μM rNTPs and without FMN. The time of addition post-initiation are 15, 30, 60, and 240 seconds.

(G) The fluoride riboswitch samples were initially transcribed for 60 seconds with 3 μM rNTPs. Subsequently, the TMO-treated sample received 100 mM TMO, and the rNTP Rev. sample received 100 mM TMO, then allowed to react for 60 seconds, followed by the addition of 1 mM rNTPs and 1 mM $MgCl_2$.

(H) Scheme for CoT-MaP processing and data analysis. Probed nascent transcripts are isolated, ligated to 3’ adapters, reverse transcribed for mutational profiling, and subjected to sequencing. Read counts and reactivity per transcript are consolidated into a coupled read-depth profile and reactivity matrix along the transcriptional coordinate for structural analysis.

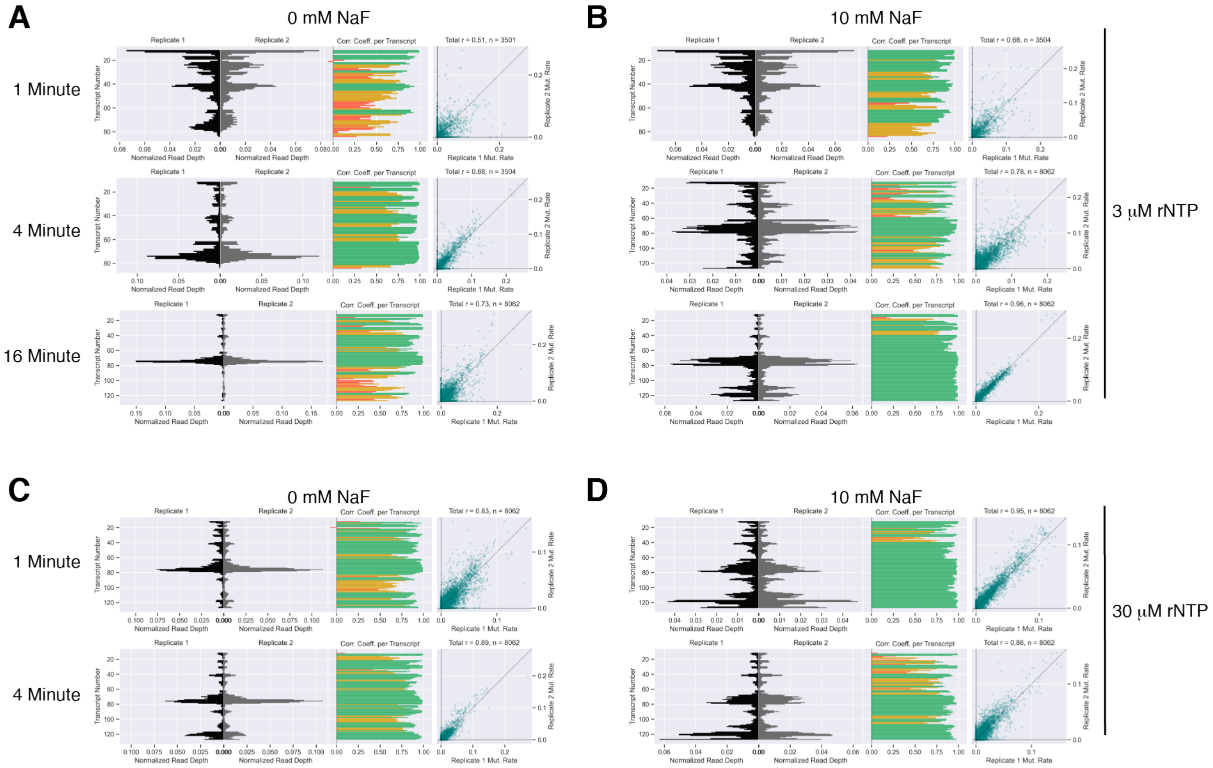


**Figure S2. CoT-MaP profiles of fluoride riboswitch across conditions, related to Figure 2**

Comparison of read depth populations per replicate, single transcript mutation rate correlations between replicates, and global mutation rate correlations amongst replicates for CoT-MaP analysis of the fluoride riboswitch carried out at:

(A) 3 μM rNTPs and 0 mM NaF for transcription times of 1, 4, and 16 minutes.

(B) 3 μM rNTPs and 10 mM NaF for transcription times of 1, 4, and 16 minutes.

(C) 30 μM rNTPs and 0 mM NaF for transcription times of 1 and 4 minutes.

(D) 30 μM rNTPs and 10 mM NaF for transcription times of 1 and 4 minutes.

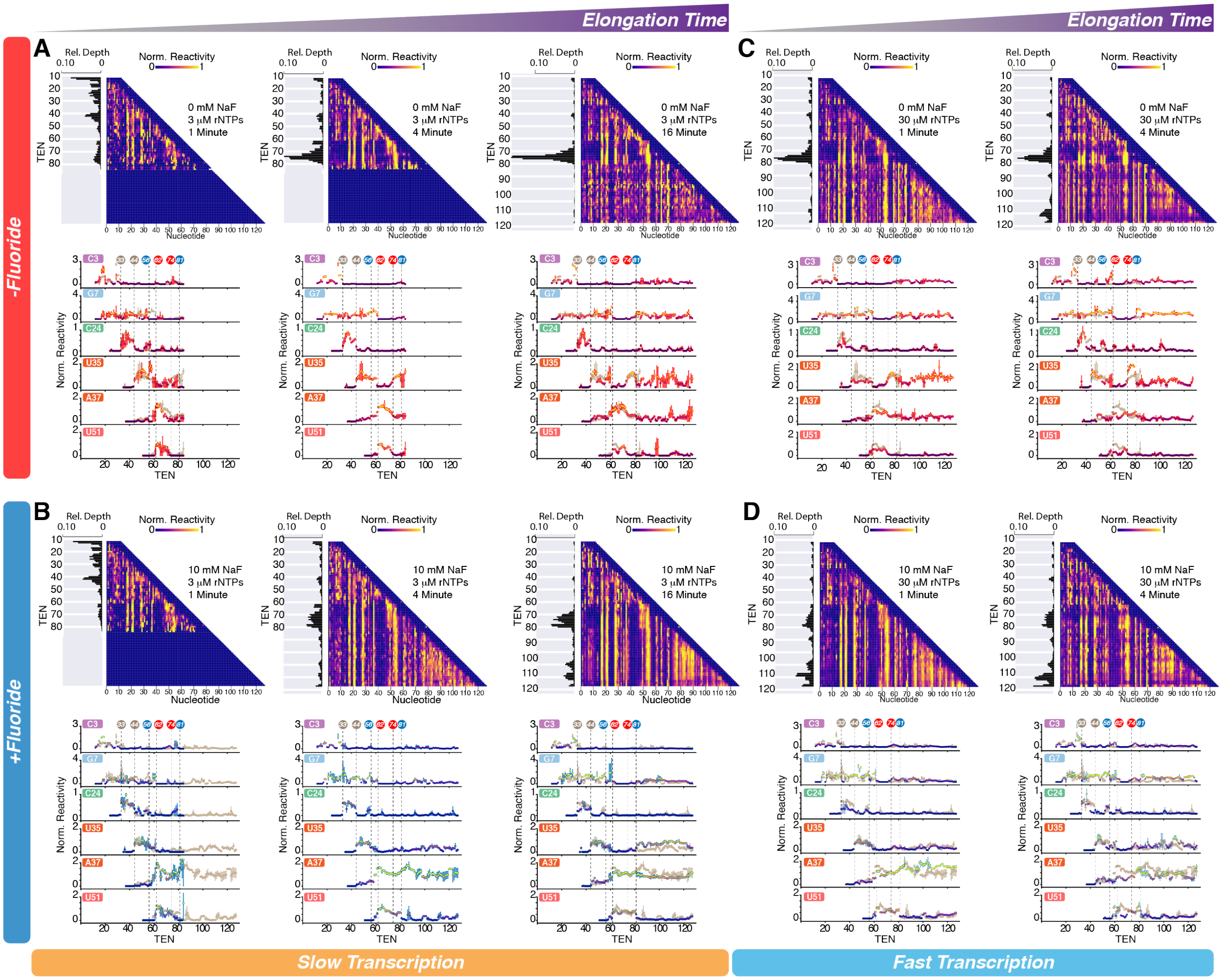


**Figure S3. Time-dependent CoT-MaP of the fluoride riboswitch, related to Figure 2**

CoT-MaP matrices and representative nucleotide slices for transcription carried out at,

(A) 3 μM rNTPs and 0 mM NaF with transcription times of 1, 4, and 16 minutes.

(B) 3 μM rNTPs and 10 mM NaF with transcription times of 1, 4, and 16 minutes.

(C) 30 μM rNTPs and 0 mM NaF with transcription times of 1 and 4 minutes.

(D) 30 μM rNTPs and 10 mM NaF with transcription times of 1 and 4 minutes.

Shown in beige are reference nucleotide slices obtained at 3 μM rNTPs, 4-min, and 0 mM NaF in (A and C) and at 3 μM rNTPs, 4-min, and 10 mM NaF in (B and D).

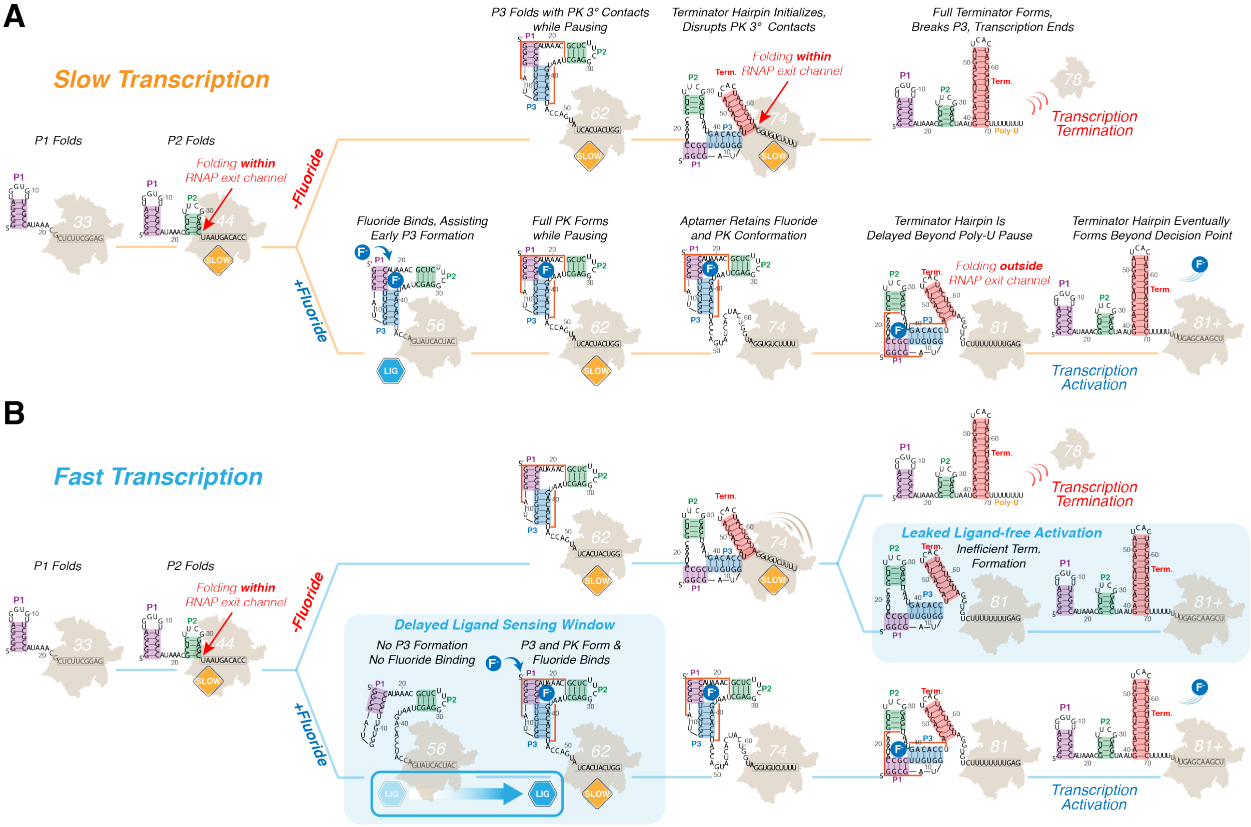


**Figure S4. Folding pathways of the fluoride riboswitch, related to Figure 2**

(A) Secondary structures of co-transcriptional folding of the fluoride riboswitch in the absence and presence of 10 mM NaF under the slow transcription condition of 3 $\mu$M rNTPs.

(B) Secondary structures of co-transcriptional folding of the fluoride riboswitch in the absence and presence of 10 mM NaF under the fast transcription condition of 30 $\mu$M rNTPs. Secondary structures generated using TMO reactivities are designated by its TEN. Helices P1-P3 and the terminator stem are colored individually, and tertiary interactions are represented by orange lines.

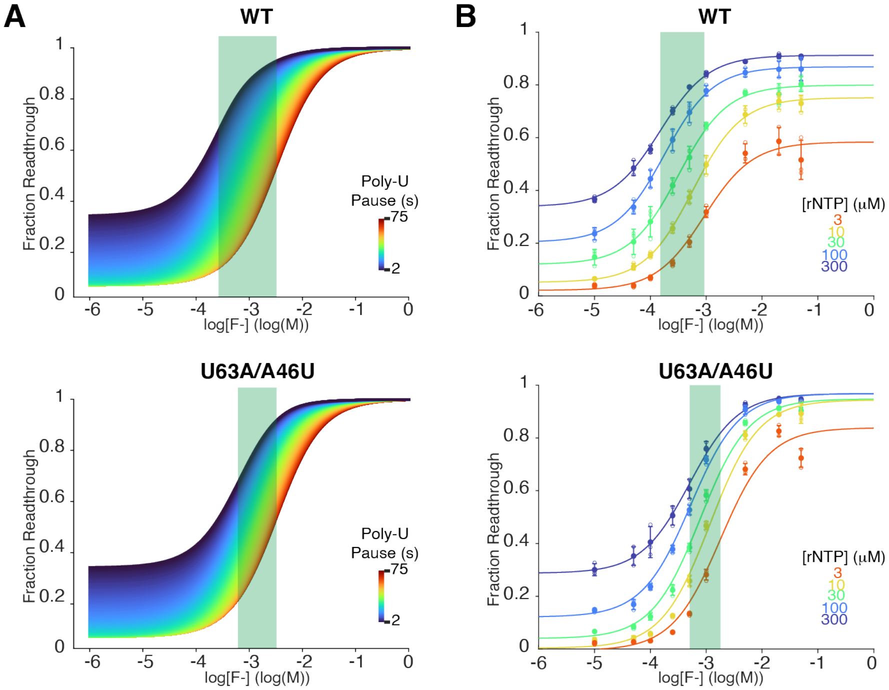


**Figure S5. Single-round transcription and kinetic simulation of the fluoride riboswitch pausing mutant, related to Figure 2**

(A) Simulated ligand response of the wild type (WT) and the U63A/A46U mutant fluoride riboswitch using parameters determined by Zhao *et al*.[38], where the time spent in the ligand-sensing phase for the mutant is reduced by about 10-fold. Green boxes denote EC50 ranges of 266-3270 μM and 614-3270 μM for the WT and mutant, respectively.

(B) End-point single-round transcription results of ligand-dependent transcription readthrough for the WT fluoride riboswitch and the U63A/A46U mutant at various rNTP concentrations. Green boxes denote EC50 ranges of 149-922 μM and 504-1800 μM for the WT and mutant, respectively. Experiments were performed in triplicate, with individual replicates plotted in open circles with averaged values represented by filled circles and error bars derived from standard deviation.

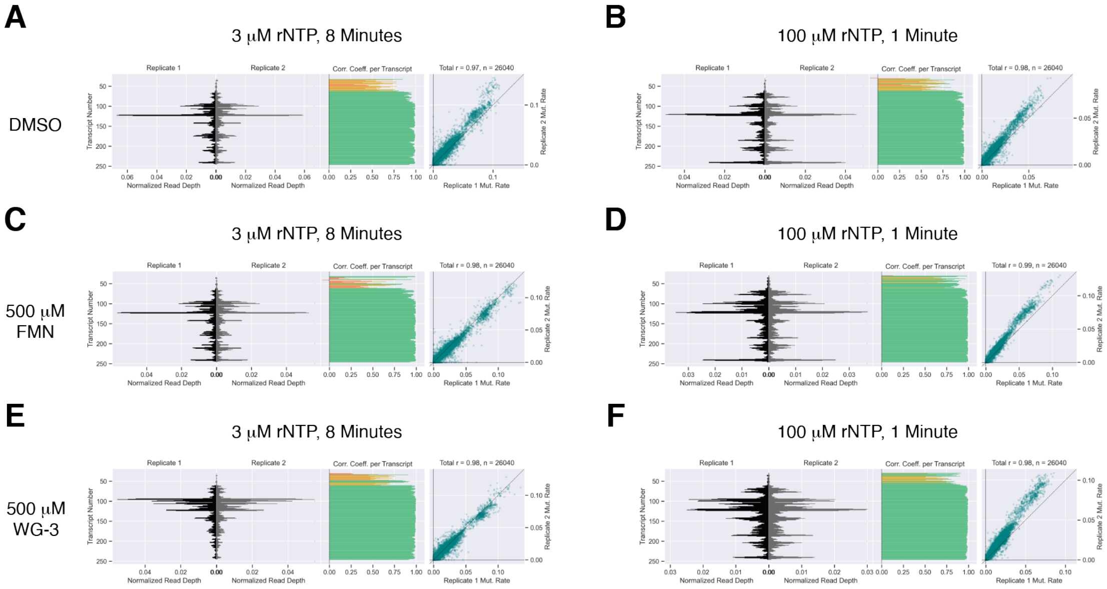


**Figure S6. CoT-MaP profiles of FMN riboswitch across conditions, related to Figure 3**

Comparison of read depth populations per replicate, single transcript mutation rate correlations between replicates, and global mutation rate correlations amongst replicates for CoT-MaP analysis of the FMN riboswitch transcribing carried out at

(A) 3 μM rNTPs for a transcription time of 8 minutes.

(B) 100 μM rNTPs for a transcription time of 1 minute.

(C) 3 μM rNTPs and 500 μM FMN for a transcription time of 8 minutes.

(D) 100 μM rNTPs and 500 μM FMN for a transcription time of 1 minute.

(E) 3 μM rNTPs and 500 μM WG3 for a transcription time of 8 minutes.

(F) 100 μM rNTPs and 500 μM WG3 for a transcription time of 1 minute.

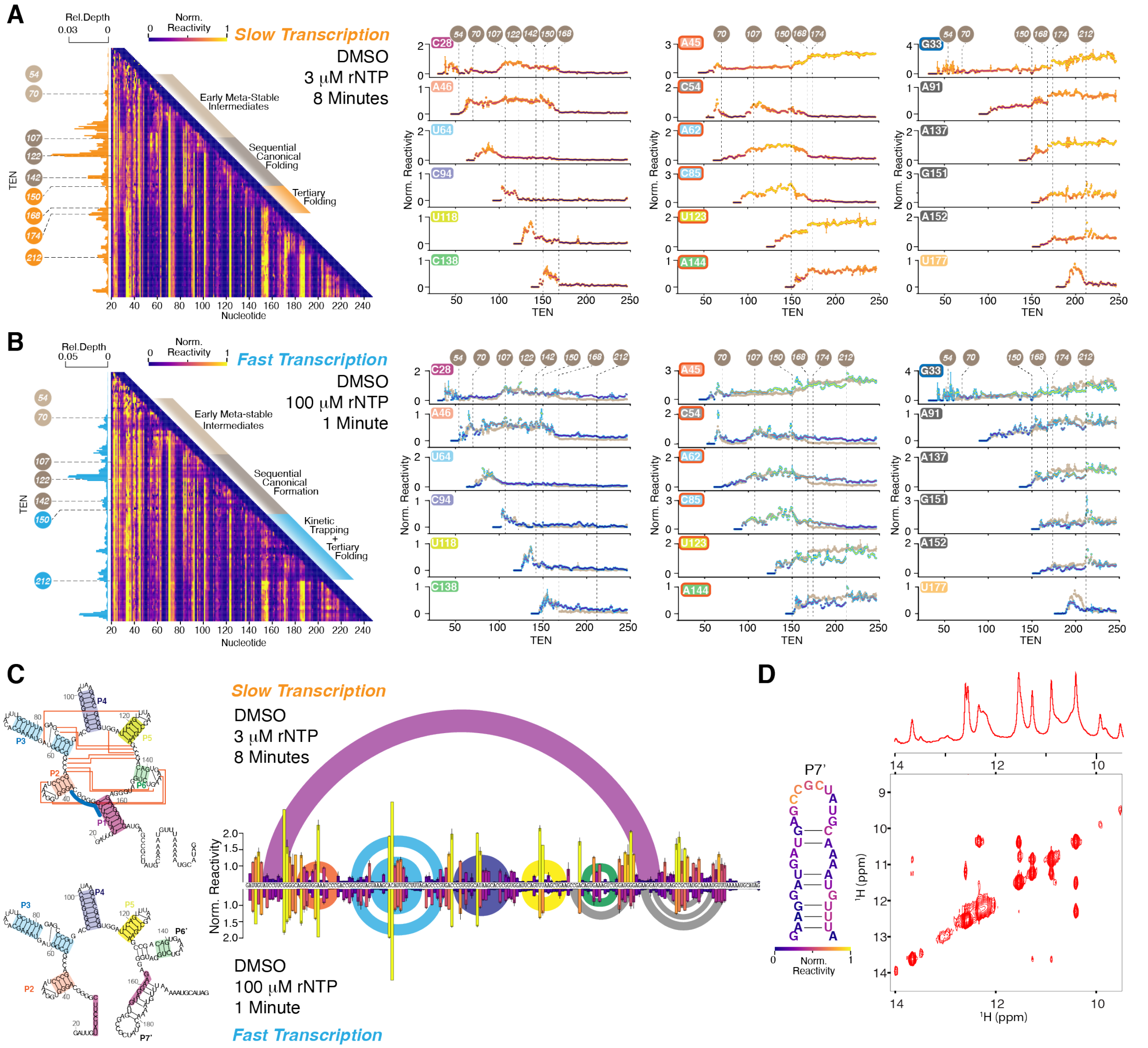


**Figure S7. CoT-MaP analysis of the ligand-free FMN riboswitch, related to Figure 3**

CoT-MaP matrices and representative nucleotide slices for transcription carried out at,

(A) 3 μM rNTPs with a transcription time of 8 minutes, reporting P1-6 (left), long-range tertiary interactions (middle) and ligand binding pocket, junction residues, and P7 (right).

(B) 100 μM rNTPs with a transcription time of 1 minute. Shown in beige are reference nucleotide slices obtained at 3 μM rNTPs and 8 minutes.

(C) Secondary structures of the FMN riboswitch aptamer at TEN 200 from slow, thermodynamically-favoring transcription (top) and fast, kinetically-favoring transcription (bottom), derived from normalized reactivity profiles from 3 $\mu$M NTPs and 8 minutes (top) and 100 $\mu$M NTPs and 1 minute (bottom). Arcs representing secondary structures are shown for each structure.

(D) Secondary structure of the P7’ stem with nucleotides colored according to normalized reactivities. 1D $^1H$ and 2D $^1H$-$^1H$ NOESY spectra of imino groups revealing numerous peaks and NOESY contacts indicative of structure.

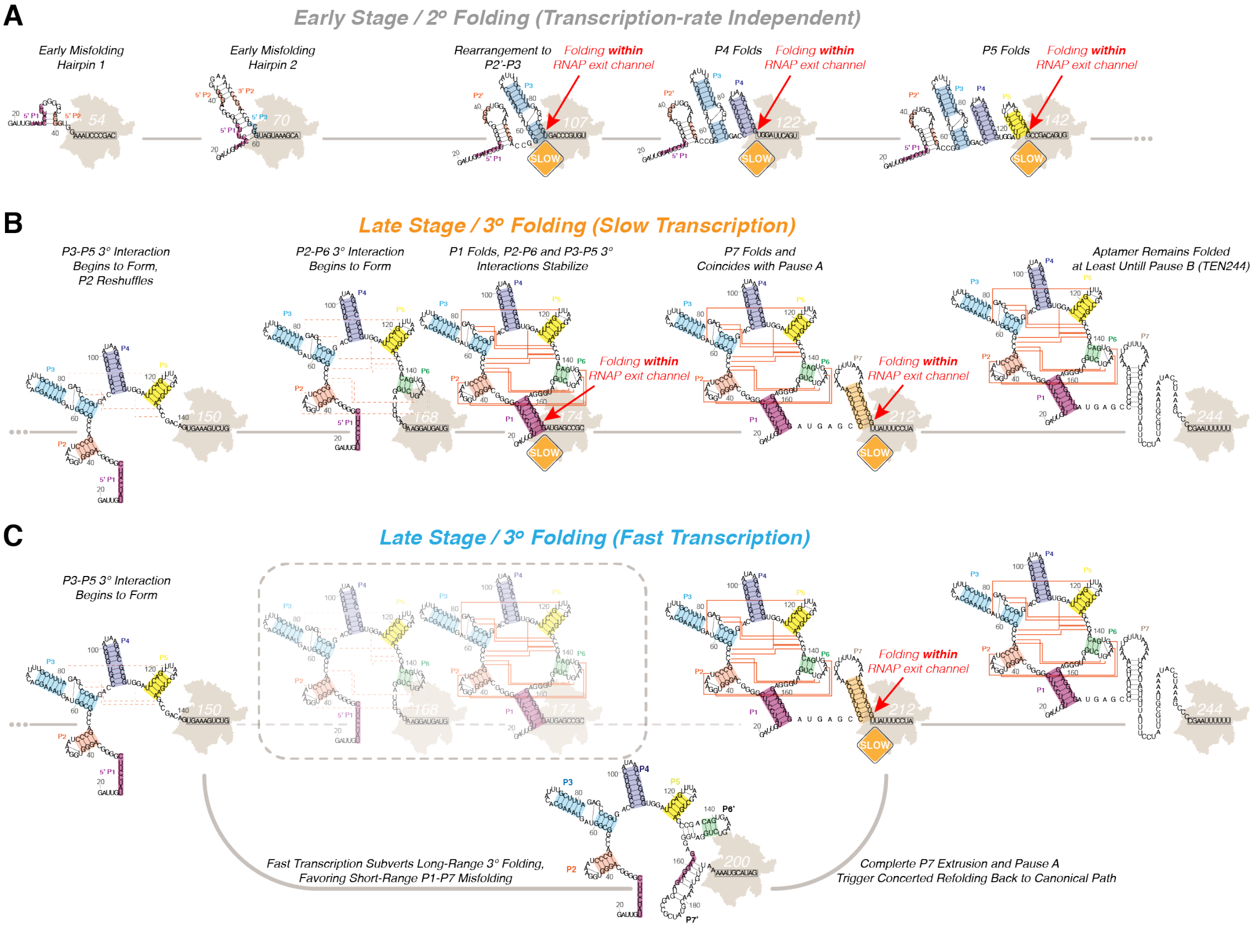


**Figure S8. Folding pathways of the ligand-free FMN riboswitch, related to Figure 3**

(A) Secondary structures of co-transcriptional folding of the early transcription stage, which exhibits transcription-rate independent folding.

(B) Secondary structures of co-transcriptional folding of the late transcription stage under the slow transcription condition of 3 $\mu$M rNTPs.

(C) Secondary structures of co-transcriptional folding of the late transcription stage under the fast transcription condition of 100 $\mu$M rNTPs, exhibiting an alternative folding pathway. Secondary structures generated using TMO reactivities are designated by its TEN. Helices P1-P6 are colored individually, and tertiary interactions are represented by orange lines.

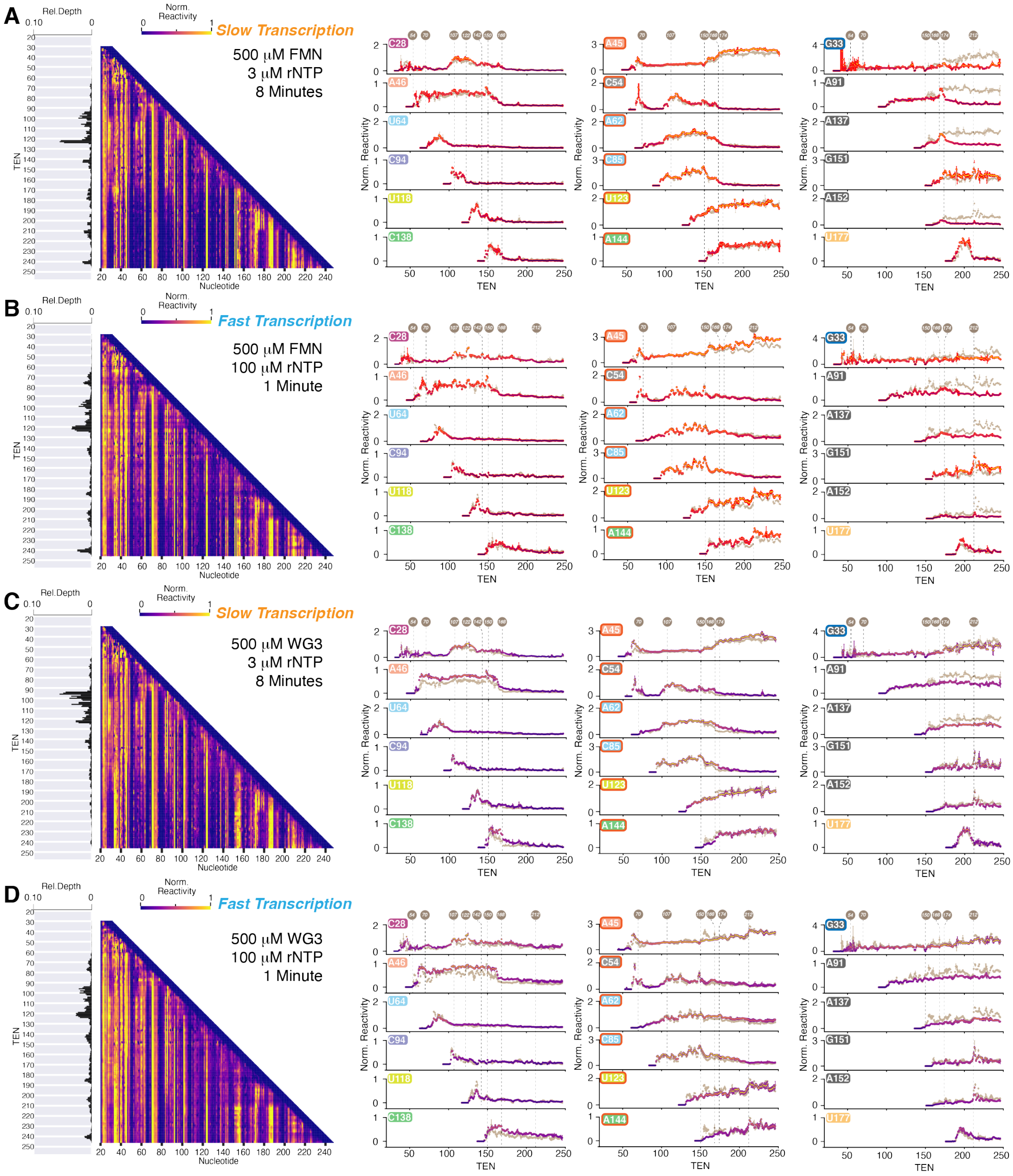


**Figure S9. Ligand-dependent CoT-MaP profiles of FMN riboswitch, related to Figure 4**

CoT-MaP matrices and representative nucleotide slices for transcription carried out at,

(A) 3 μM rNTPs and 500 μM FMN with a transcription time of 8 minutes.

(B) 100 μM rNTPs and 500 μM FMN with a transcription time of 1 minute.

(C) 3 $\mu$M rNTPs and 500 $\mu$M WG3 with a transcription time of 8 minutes.

(D) 100 $\mu$M rNTPs and 500 $\mu$M WG3 with a transcription time of 1 minute.

Shown are representative nucleotide slices reporting on P1-6 (left), long-range tertiary interactions (middle), and ligand binding pocket, junction residues, and P7 (right). Reference nucleotide slices obtained at 3 $\mu$M rNTPs, 8-min, and DMSO are shown in beige.

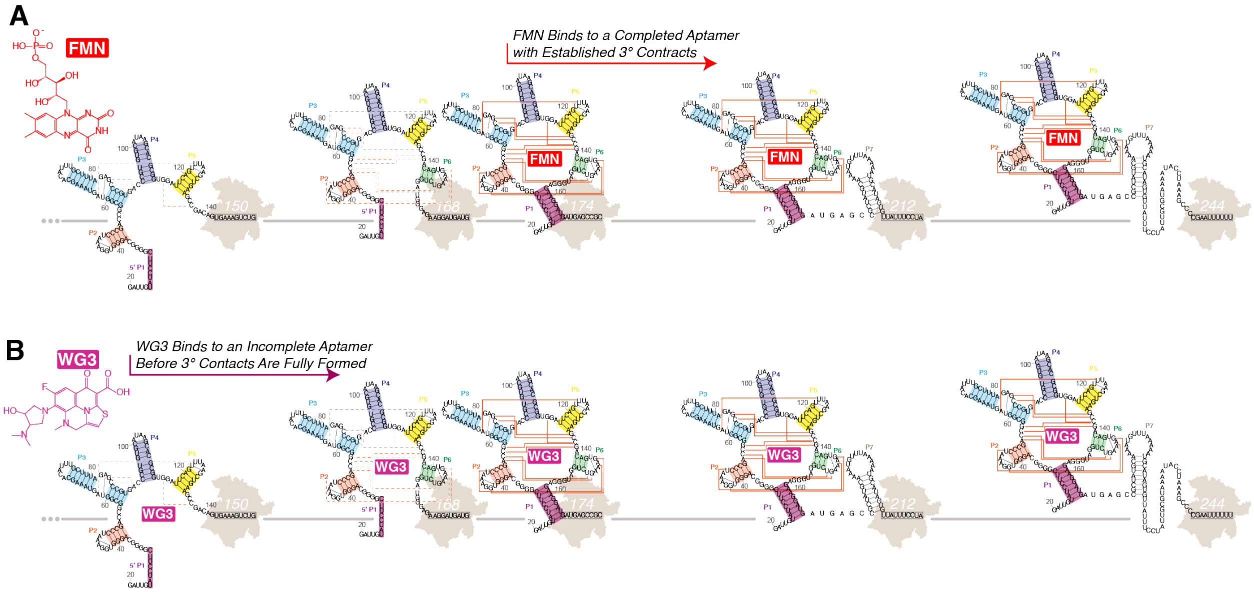


**Figure S10. Ligand-dependent Folding pathways of FMN riboswitch, related to Figure 4**

(A) Secondary structures of co-transcriptional folding in the presence of FMN ligand.

(B) Secondary structures of co-transcriptional folding in the presence of WG3 ligand.

Secondary structures generated using TMO reactivities are designated by their TENs. Helices P1-P6 are colored individually, and tertiary interactions are represented by orange lines.

**Table S1. List of DNA and RNA oligonucleotides used in this study.**

| Name | Sequence |
| --- | --- |
| Fluoride Riboswitch Template DNA | ATG CAT CTA GAT GCC AAT GAA TTC TTG ACT ATT TTA CCT CTG GCG GTG ATA ATG GTT GCA TGT AGT AAG GAG GTT GTA TGG AAG ACT AGG CGA TGG TGT TCG CCA TAA ACG CTC TTC GGA GCT AAT GAC ACC TAC CAG TAT CAC TAC TGG TAG GTG TCT TTT TTT TGA GCA AGC TAT TTA AAG AGG TGA GAA AAT TGA TTT ATA TTA TCG TTG GCA |
| FMN Riboswitch Template DNA | ATG CAT CTA GAT GCC AAT GAA TTC TTG ACT ATT TTA CCT CTG GCG GTG ATA ATG GTT GCA TGT AGT AAG GAG GTT GTA TGG AAG ACG ATT GTA TCC TTC GGG GCA GGG TGG AAA TCC CGA CCG GCG GTA GTA AAG CAC ATT TGC TTT AGA GCC CGT GAC CCG TGT GCA TAA GCA CGC GGT GGA TTC AGT TTA AGC TGA AGC CGA CAG TGA AAG TCT GGA TGG GAG AAG GAT GAT GAG CCG CTA TGC AAA ATG TTT AAA AAT GCA TAG TGT TAT TTC CTA TTG CGT AAA ATA CCT AAA GCC CCG AAT TTT TTA TAA ATT CGG GGC TTT TTT GAC GGT AAA TAA CAA AAG AGG GGA GGG AAA CAA |
| 5’ Template Primer | ATG CAT CTA GAT GCC AAT GAA TTC |
| 3’ Template Primer (Fluoride) | TGC CAA CGA TAA TAT AAA TCA ATT TTC TCA C |
| 3’ Template Primer (FMN) | TTG TTT CCC TCC CCT CTT TTG |
| O26 Oligo | GTC TTC CAT ACA ACC TCC TTA CTA CAT |
| 3’ RT RNA Adapter | /5Phos/CUA GAU CGC AAC UCG GGC ACC AAG GA /ddC/ |
| Step 1 5’ Primer | CCC TAC ACG ACG CTC TTC CGA TCT NNN NNA TGT AGT AAG GAG GTT GTA TGG AAG |
| Step 1 3’ Primer/RT Primer | GAC TGG AGT TCA GAC GTG TGC TCT TCC GAT CTN NNN NTT GTC CTT GGT GCC CGA GT |

**Table S2. Transcription conditions, chase buffers, and riboswitch constructs.**

| Transcription Condition | Chase Buffer Stock | Construct |
| --- | --- | --- |
| 3 µM NTP, [0-50] mM NaF | 10.5 µM NTP, [0-175] mM NaF | Fluoride |
| 10 µM NTP, [0-50] mM NaF | 35 µM NTP, [0-175] mM NaF | Fluoride |
| 30 µM NTP, [0-50] mM NaF | 105 µM NTP, [0-175] mM NaF | Fluoride |
| 100 µM NTP, [0-50] mM NaF | 350 µM NTP, [0-175] mM NaF | Fluoride |
| 300 µM NTP, [0-50] mM NaF | 1050 µM NTP, [0-175] mM NaF | Fluoride |
| 3 µM NTP, DMSO | 10.5 µM NTP, 20% DMSO | FMN |
| 3 µM NTP, 500 µM FMN | 10.5 µM NTP, 1750 µM FMN, 20% DMSO | FMN |
| 3 µM NTP, 500 µM WG3 | 10.5 µM NTP, 1750 µM WG3, 20% DMSO | FMN |
| 100 µM NTP, DMSO | 350 µM NTP, 20% DMSO | FMN |
| 100 µM NTP, 500 µM FMN | 350 µM NTP, 1750 µM FMN, 20% DMSO | FMN |
| 100 µM NTP, 500 µM WG3 | 350 µM NTP, 1750 µM WG3, 20% DMSO | FMN |
| 3 µM NTP, 500 µM FMN/WG3 | 10.5 µM NTP, 1750 µM FMN/WG3, 30% DMSO | FMN |
| 100 µM NTP, 500 µM FMN/WG3 | 350 µM NTP, 1750 µM FMN/WG3, 30% DMSO | FMN |

All chase buffers have 20 mM Tris (pH 8.0), 20 mM NaCl, 100 µM EDTA, 1 mg/mL Heparin.

**Table S3. Per nucleotide normalization values for fluoride riboswitch data.**

| Condition | A | C | G | U |
|---|---|---|---|---|
| 3 µM NTP, 1 Minute, 0 mM NaF | 0.04517 | 0.07753 | 0.01125 | 0.03054 |
| | 0.05407 | 0.07079 | 0.01847 | 0.03028 |
| 3 µM NTP, 4 Minute, 0 mM NaF | 0.06029 | 0.09262 | 0.01403 | 0.02999 |
| | 0.05945 | 0.08906 | 0.03061 | 0.03019 |
| 3 µM NTP, 16 Minute, 0 mM NaF | 0.05009 | 0.07797 | 0.01398 | 0.02708 |
| | 0.05013 | 0.07863 | 0.01501 | 0.02687 |
| 3 µM NTP, 1 Minute, 10 mM NaF | 0.04851 | 0.06730 | 0.01900 | 0.03273 |
| | 0.04802 | 0.07074 | 0.01587 | 0.03556 |
| 3 µM NTP, 4 Minute, 10 mM NaF | 0.05224 | 0.07663 | 0.01931 | 0.03018 |
| | 0.06434 | 0.08630 | 0.02342 | 0.03147 |
| 3 µM NTP, 16 Minute, 10 mM NaF | 0.04075 | 0.05931 | 0.02828 | 0.02409 |
| | 0.04323 | 0.06551 | 0.03389 | 0.02383 |
| 30 µM NTP, 1 Minute, 0 mM NaF | 0.04569 | 0.06770 | 0.01464 | 0.02567 |
| | 0.05101 | 0.07074 | 0.01601 | 0.02686 |
| 30 µM NTP, 4 Minute, 0 mM NaF | 0.03304 | 0.04408 | 0.01849 | 0.01646 |
| | 0.03739 | 0.05125 | 0.01725 | 0.02122 |
| 30 µM NTP, 1 Minute, 10 mM NaF | 0.03938 | 0.05292 | 0.02112 | 0.02402 |
| | 0.04381 | 0.05705 | 0.02316 | 0.02527 |
| 30 µM NTP, 4 Minute, 10 mM NaF | 0.02125 | 0.03248 | 0.01995 | 0.01554 |
| | 0.02231 | 0.02987 | 0.02106 | 0.01373 |

Values are the average of the top 90-$95^{th}$ percentile of mutation rates from all transcriptional intermediates in each set.

**Table S4. Per nucleotide normalization values for FMN riboswitch data.**

| Condition | A | C | G | U |
| --- | --- | --- | --- | --- |
| 3 µM NTP, 8 Minute, DMSO | 0.05305 | 0.03237 | 0.00575 | 0.02684 |
| | 0.06370 | 0.03562 | 0.00671 | 0.02931 |
| 3 µM NTP, 8 Minute, 500 µM FMN | 0.05033 | 0.03006 | 0.00506 | 0.02955 |
| | 0.04703 | 0.02872 | 0.00492 | 0.02847 |
| 3 µM NTP, 8 Minute, 500 µM WG3 | 0.04487 | 0.02804 | 0.00498 | 0.02608 |
| | 0.04365 | 0.02625 | 0.00487 | 0.02543 |
| 100 µM NTP, 1 Minute, DMSO | 0.02635 | 0.01633 | 0.00324 | 0.01431 |
| | 0.03366 | 0.01953 | 0.00423 | 0.01810 |
| 100 µM NTP, 1 Minute, 500 µM FMN | 0.03261 | 0.01852 | 0.00409 | 0.02008 |
| | 0.04233 | 0.02438 | 0.00447 | 0.02346 |
| 100 µM NTP, 1 Minute, 500 µM WG3 | 0.03495 | 0.01877 | 0.00470 | 0.02209 |
| | 0.04686 | 0.02692 | 0.00554 | 0.02664 |

Values are the average of the top 90-95$^{th}$ percentile of mutation rates from all transcriptional intermediates in each set.
